# Loss of USP7 couples lysosome activation and mitochondrial dysfunction to enhance mitophagy

**DOI:** 10.64898/2026.12.14.773822

**Authors:** Zhiyuan Li, Alistair Langlands, Marek Gierlinski, Ian G. Ganley

## Abstract

Mitophagy is a central mitochondrial quality control pathway that selectively eliminates damaged or excess mitochondria via autophagy, yet how mitochondrial dysfunction is coordinated with lysosomal degradative capacity during this process remains unclear. Here, we performed a systematic siRNA screen targeting human E3 ligases and deubiquitylases (DUBs) using the mito-QC reporter system in the absence of Parkin overexpression and identified the deubiquitylase USP7 as a potent negative regulator of mitophagy. Integrated proteomic and transcriptomic analyses, together with genetic and pharmacological validation, revealed that USP7 loss of function activates a TFEB/TFE3-dependent lysosomal program. This simultaneously induces mitochondrial dysfunction characterized by mitochondrial depolarization and impaired respiratory capacity. Mechanistically, we identified the mitochondrial ribosomal protein MRPL36 as a critical mediator linking USP7 loss to reduced levels of the mtDNA-encoded complex IV subunits MT-CO2 and MT-CO1, and to subsequent PINK1 stabilization and mitophagy induction. Importantly, pharmacological inhibition of USP7 enhanced mitophagy in mouse skeletal muscle in vivo and in primary cortical neurons ex vivo. Together, our findings establish a dual regulatory mechanism in which USP7 loss coordinates lysosomal activation and mitochondrial priming to regulate mitophagy, which exemplifies how organelle damage can be linked with degradative capacity during mitochondrial quality control.

## Introduction

Mitochondrial quality control is essential for cellular homeostasis and operates through multiple mechanisms, including secretion of damaged mitochondria, proteasomal degradation of outer mitochondrial membrane proteins, mitochondrial-derived vesicles, and mitophagy [1]. Mitophagy, the selective autophagic elimination of mitochondria, is among the best-characterized of these pathways and can proceed through sequestosome-like receptor (SLR)-dependent or SLR-independent routes [2–4]. The most extensively studied SLR-dependent pathway is driven by the kinase PINK1 and the E3 ubiquitin ligase Parkin. Loss of mitochondrial membrane potential stabilizes PINK1 on the outer mitochondrial membrane, where it phosphorylates both ubiquitin and Parkin. Activated Parkin then ubiquitylates outer membrane proteins, priming mitochondria for recognition by SLRs such as OPTN and NDP52, which link them to the autophagy machinery [4]. However, this pathway is typically studied using potent depolarizing agents such as CCCP, often in cells overexpressing Parkin. As a result, the physiological conditions under which PINK1/Parkin-dependent mitophagy is induced remain unclear [4]. More broadly, although SLR-dependent and SLR-independent pathways are mechanistically distinct, both are regulated by ubiquitylation [5]. Given that the human genome encodes more than 800 E3 ubiquitin ligases and deubiquitylases (DUBs), it is likely that additional, as yet unidentified, E3s and DUBs regulate mitophagy under physiological conditions.

Efficient mitophagy also requires coordination between the signals that prime mitochondria for removal and the lysosomal capacity to degrade them [4]. Mitochondrial dysfunction, which can cause loss of membrane potential, is one such priming signal. For example, disruption of mitochondrial translation, which is needed to synthesize the mtDNA-encoded subunits of the respiratory chain, impairs oxidative phosphorylation (OXPHOS), promotes mitochondrial dysfunction and underlies a wide range of human diseases [6–8]. On the degradative side, the MiT/TFE transcription factors TFEB and TFE3 drive lysosomal biogenesis and autophagy through the Coordinated Lysosomal Expression and Regulation (CLEAR) gene network [9–11] and have been implicated in mitophagy [12–14]. Whether mitochondrial dysfunction and lysosomal activity are mechanistically coupled to drive mitophagy, however, remains an open question.

Here, we performed a systematic siRNA screen targeting 836 human E3 ligases and DUBs using the mito-QC reporter [15] in the absence of Parkin overexpression, and identified the deubiquitylase USP7 as a potent negative regulator of mitophagy. Mechanistically, loss of USP7 has two concurrent effects: it activates TFEB/TFE3-dependent lysosomal programs, and it impairs mitochondrial function through an MRPL36-dependent loss of mtDNA-encoded complex IV subunits. These findings establish a framework in which mitochondrial dysfunction and lysosomal activation are co-ordinately regulated to drive mitophagy and show that efficient mitochondrial clearance requires coupling between mitochondrial priming and lysosomal competence.

## Results

### siRNA screening identifies USP7 as a mitophagy suppressor

Currently, only a small number of E3 ligases and DUBs, such as Parkin, USP30, FBXL4, MUL1, SIAH1 and ARIH1 [16–23], have been reported to regulate mitophagy among the ∼800 members of these families. However, most previous studies relied on Parkin overexpression systems, which does not reflect physiological conditions. Therefore, identifying E3 ligases and DUBs that regulate Parkin-independent mitophagy is important both scientifically and therapeutically, particularly for diseases associated with mitochondrial dysfunction, such as neurodegenerative disorders. To address this, a fully automated high content mitophagy screen assay was developed based on the tandem mCherry-GFP mito-QC reporter assay (delivery of mitochondria to acidic lysosomes quenches the reporter’s GFP fluorescence while preserving that of mCherry, allowing facile quantitation of ‘mCherry-only’ mitolysosomes [24]). In short, mito-QC ARPE19 cells (Figure S1A) [25] were transfected with an siRNA SMARTpool (4 individual siRNAs targeting the same gene) library targeting 836 E3 ligases and DUBs (Table S1). Oligomycin A/antimycin A (O/A)-induced mitophagy was then assessed using a high-resolution imaging platform and CellProfiler platform (Figure 1A). As a quality control for the screening assay, representative datasets of replicates 1 and 2 were compared, revealing a strong correlation (Figure S1B). Mitophagy hits were defined using three criteria: i) fold change in mitolysosome numbers (FC > 1.4 for positive regulators and FC < 1/1.5 for negative regulators) relative to the siRNA negative control; ii) p value < 0.05; and iii) a Z-score (representing the number of standard deviations from the mean of the negative control) > 3 (Figure 1B,C). Top candidate hits were subsequently validated using the four individual siRNAs derived from each SMARTpool (Figure 1D, Figure S1C and S2D). Hits showing consistent phenotypes and efficient knockdown with at least three individual siRNAs were selected for knockout validation. Among these, the DUB USP7 emerged as a robust candidate regulator of mitophagy (Figure 1B). Individual USP7 siRNAs consistently enhanced both basal and damage-induced mitophagy, as assessed by flow cytometry and microscope imaging which are widely used for measuring mitophagy activity [26,27], and correlated with efficient USP7 knockdown (Figure S1C and S2D).

**Figure 1.**
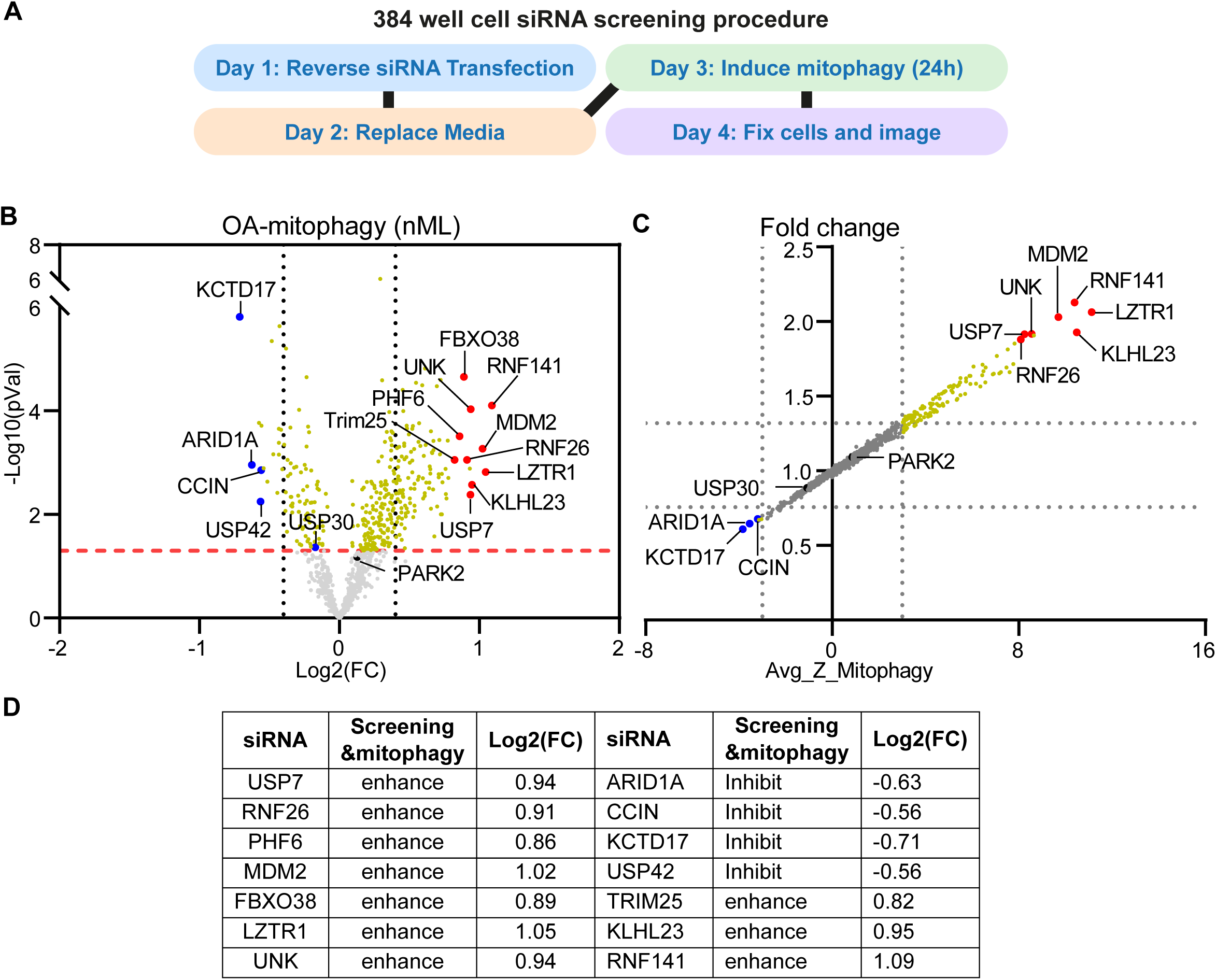
Identification of mitophagy regulators by siRNA screening of human E3 ligases and DUBs using the mito-QC reporter system. (**A**) Workflow of the siRNA screening strategy. (**B**) Volcano plot highlighting E3 ligases and DUBs regulating OA-induced mitophagy in ARPE-19 cells based on fold change and p value, highlighting both positive (blue) and negative (red) regulators. (**C**) Z-score analysis highlighting E3 ligases and DUBs regulating OA-induced mitophagy in ARPE-19 cells based on fold change and Z-score distribution. (**D**) Top candidate hits identified from combined analyses of fold change, p value, and Z-score.

Notably, from the screen, Parkin was not identified as a regulator of mitophagy, which is consistent with the low, undetectable level of Parkin in these cells (Figure S1A) and alternate E3 ligases regulating mitophagy. Furthermore, depletion of USP30, a known antagonist of Parkin-dependent mitophagy [16], also had no effect (Figure 1B,C). However, the time course of siRNA depletion (48 h) may not have been sufficient, given that longer time courses of USP30 inhibition are needed to see an effect on mitophagy [28,29].

### USP7 loss of function enhances mitophagy

To achieve complete loss of USP7, USP7 knockout (USP7-KO) cells were generated using CRISPR/Cas9-mediated genome editing. Attempts to generate USP7 KO ARPE-19 cells were unsuccessful, possibly due to lethality associated with USP7 loss [30]. However, multiple clones were successfully generated in U2OS cells and confirmed by genomic sequencing (Figure S2A and S2B). Clone N8 was used for all experiments involving knockout clones except those shown in Figure S2C, which used clone C1 to confirm phenotype matched clone N8. As phenotypes observed in knockout clones may arise from gRNA off-target effects or clonal variation, rescue experiments were performed to confirm USP7 specificity. U2OS USP7-KO cells rescued with empty vector (–), wild-type (WT) USP7, or catalytically dead USP7 (C223A) were validated using the established USP7 substrate TRIM27 as a functional readout of USP7 activity [31,32]. USP7-KO cells rescued with empty vector or USP7-C223A displayed markedly reduced TRIM27 levels compared with WT USP7 rescue cells, confirming loss of USP7 catalytic activity (Figure 2A). We next analysed mitophagy in these cell lines and confirmed that USP7 negatively regulates mitophagy through its deubiquitylase activity (Figure 2B,C and Figure S2C).

**Figure 2.**
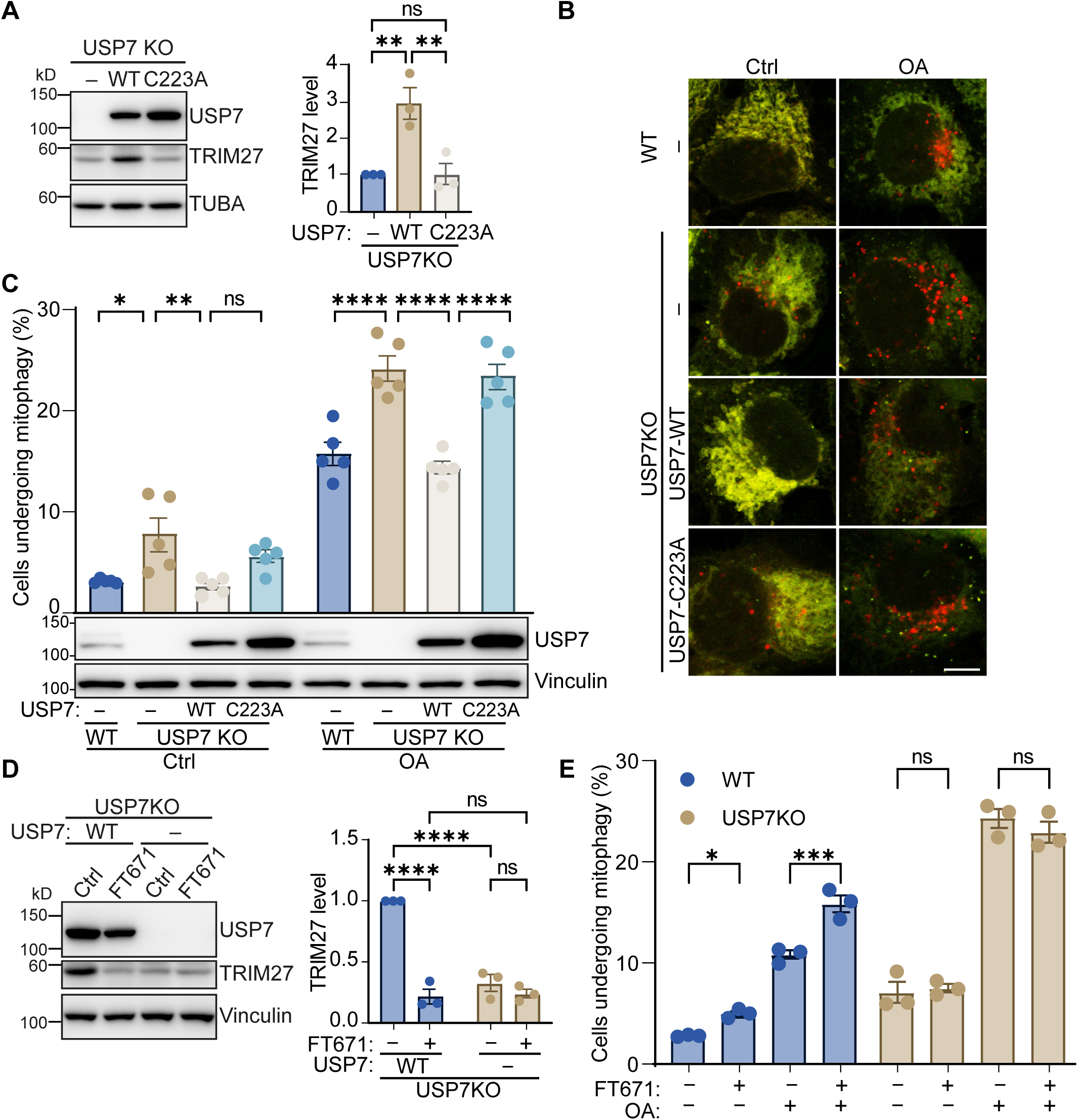
USP7 functions as a negative regulator of mitophagy. (**A**) Validation of USP7 knockout and rescue using the USP7 substrate TRIM27. U2OS USP7 knockout cells rescued with empty vector (–), wild-type (WT), or catalytically dead USP7 (C223A) were validated by examining the protein levels of the USP7 substrate TRIM27. Representative western blots and quantification of TRIM27 levels are shown. Data are shown as mean ± SEM (n=3), significance calculated using one-way ANOVA followed by Tukey’s multiple comparisons test. (**B**) Representative images corresponding to Figure 2C. Scale bar, 10 μm. (**C**) USP7 knockout and rescue analysis of mitophagy. U2OS WT or USP7 knockout cells rescued with empty vector (–), WT USP7, or catalytically dead USP7 (C223A) were treated with O/A for 24 h prior to mitophagy analysis by flow cytometry. Representative western blots showing USP7 expression levels are included. Data are shown as mean ± SEM (n=5), significance calculated using two-way ANOVA followed by Tukey’s multiple comparisons test. (**D**) Reciprocal validation between USP7 knockout and the USP7 inhibitor FT671. U2OS USP7 knockout cells rescued with empty vector (–) or WT USP7 were treated with the USP7 inhibitor FT671 for 24 h prior to western blot analysis to assess the effect of FT671 on TRIM27 levels. Representative western blots and quantification of TRIM27 levels are shown. Data are shown as mean ± SEM (n=3), significance calculated using two-way ANOVA followed by Šídák’s multiple comparisons test. (**E**) Validation of FT671 specificity for mitophagy using USP7 knockout cells. U2OS WT or USP7 knockout cells were treated with FT671 and/or oligomycin A/antimycin A (O/A) for 24 h prior to mitophagy analysis by flow cytometry. Data are shown as mean ± SEM (n=3), significance calculated using two-way ANOVA followed by Holm-Šídák’s multiple comparisons test. For all experiments, statistical significance is indicated as follows: *p < 0.05, **p < 0.01, ***p < 0.001, ****p < 0.0001; ns, not significant.

To further determine whether USP7 catalytic activity is required for mitophagy, pharmacological inhibition of USP7 was employed using FT671 - a reversible and selective USP7 inhibitor [33]. To validate FT671 specificity, WT and USP7-KO cells were used for reciprocal validation experiments. Consistent with the observations in USP7-KO cells above, pharmacological inhibition of USP7 by FT671 reduced TRIM27 levels in WT cells, but not in USP7-KO cells (Figure 2D), confirming the specificity of FT671. Functionally, FT671 significantly enhanced both basal and O/A-induced mitophagy, and this effect was abolished in USP7-KO cells, demonstrating that the effect of FT671 on mitophagy is USP7-dependent (Figure 2E).

In addition, general autophagy analysis, using the auto-QC reporter (mCherry-GFP-LC3) [34], revealed that basal autophagy was also elevated in USP7-KO and USP7-C223A cells, whereas EBSS-induced autophagy showed comparatively less enhancement (Figure S2D). This may reflect a ceiling effect caused by the already elevated autophagic flux under starvation conditions. Regardless and collectively, these results demonstrate that USP7 and its catalytic activity function as negative regulators of autophagy and mitophagy.

### USP7 loss of function activates lysosomal programs

To investigate the molecular mechanisms underlying USP7-regulated mitophagy, unbiased proteomic and transcriptomic analyses were performed using USP7-KO cells reconstituted with empty vector, WT USP7, or catalytically dead USP7-C223A. As a technical quality control for both datasets, principal component analysis (PCA) confirmed clear separation between WT USP7 and either empty vector or USP7-C223A samples, indicating substantial differences in their molecular profiles (Figure S3A and S3B). Consistently, as a functional quality control, the number of significantly altered proteins (FC > 1.5, FDR < 0.05) was markedly higher in comparisons between WT and empty vector or WT and USP7-C223A than between empty vector and USP7-C223A, supporting a strong similarity loss of USP7 protein versus loss of USP7 catalytic activity (Figure S3C).

Bioinformatic analysis was performed and the KEGG_LYSOSOME pathway emerged as the top 1 enriched pathway in the proteomics dataset and among the top 3–4 enriched pathways in the transcriptomic dataset (Figure 3A,B). To further visualize lysosomal proteins altered in the proteomics dataset, CURTAIN analysis was performed [35], revealing significant upregulation of a subset of lysosomal proteins, including CTSB, CTSH, HEXB, GALC, and NPC1 in USP7-KO cells rescued with empty vector or USP7-C223A compared with WT USP7 (Figure S3D).

**Figure 3.**
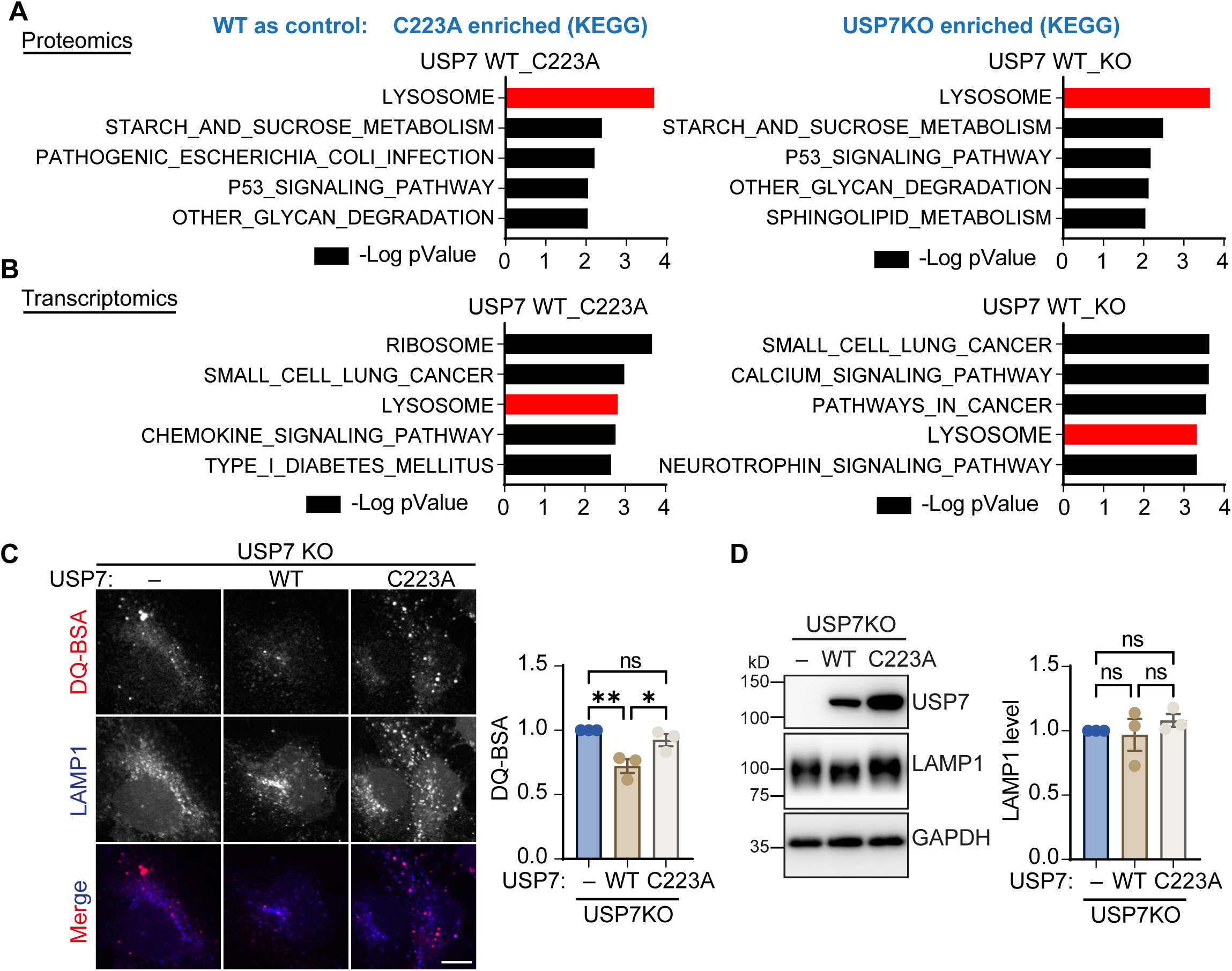
Loss of USP7 function activates the lysosomal pathway revealed by proteomic and transcriptomic analyses. (**A**) GSEA KEGG pathway analysis of the proteomics dataset highlighting the top altered gene sets. KEGG_LYSOSOME was identified as the top enriched pathway. Proteomic data were generated from USP7-KO cells with empty vector (–), WT USP7, or catalytically dead USP7 (C223A). Comparisons between WT and C223A, as well as WT and empty vector (–), are shown side-by-side to highlight the most significantly altered pathways. The c2.cp.kegg.v7.4 database was used for GSEA analysis. (**B**) GSEA KEGG pathway analysis of the transcriptomic dataset highlighting the top altered gene sets. KEGG_LYSOSOME ranked among the top enriched pathways (top 3–4). Transcriptomic data were obtained from USP7-KO cells with empty vector (–), WT USP7, or catalytically dead USP7 (C223A). Comparisons between WT and C223A, as well as WT and empty vector (–), are presented side-by-side to highlight significantly altered pathways. The c2.cp.kegg.v7.4 database was used for GSEA analysis. (**C**) DQ Red BSA assay showing enhanced lysosomal degradative activity in USP7 loss of function cells. USP7-KO cells with empty vector (–), WT USP7, or catalytically dead USP7 (C223A) were incubated with DQ Red BSA for 2 h, followed by washout and an additional 2 h chase in complete DMEM medium. Cells were then either fixed and co-stained with LAMP1 for confocal microscopy or fixed for flow cytometry quantification of DQ Red BSA fluorescence intensity. Scale bar, 10 μm. Data are shown as mean ± SEM (n=3), significance calculated using one-way ANOVA followed by Tukey’s multiple comparisons test. (**D**) Analysis of LAMP1 protein levels as a control for lysosomal abundance. USP7-KO cells with empty vector (–), WT USP7, or USP7-C223A mutant were analyzed for LAMP1 protein expression by western blotting. Data are shown as mean ± SEM (n=3), significance calculated using one-way ANOVA followed by Tukey’s multiple comparisons test. For all experiments, statistical significance is indicated as follows: *p < 0.05, **p < 0.01; ns, not significant.

To functionally assess lysosomal degradative activity, we used DQ-BSA, consisting of self-quenched BODIPY dye conjugates of Bovine Serum Albumin. When added to culture media, DQ-BSA is taken up by cells via fluid-phase endocytosis and delivered to lysosomes. Here, proteolytic cleavage reverses fluorophore quenching, generating brightly fluorescent fragments that enable visualization and quantification of lysosomal proteolytic activity [36]. Consistent with the proteomic data, DQ-BSA fluorescence intensity was markedly increased in USP7-KO cells rescued with empty vector or USP7-C223A compared with WT USP7, whereas LAMP1 staining intensity remained largely unchanged (Figure 3C, left). Furthermore, the enhanced lysosomal degradative activity indicated by DQ-BSA staining was quantitatively confirmed by flow cytometry in USP7-KO with empty vector or USP7-C223A cells (Figure 3C, right). In agreement with these observations, western blot analysis showed that total LAMP1 protein levels were not significantly altered by USP7 loss or catalytic inactivation (Figure 3D). Collectively, these results demonstrate that loss of USP7 function enhances lysosomal activity, suggesting that this may contribute to the elevated mitophagy and general autophagy observed in USP7-deficient cells.

### TFEB/TFE3 mediate mitophagy downstream of USP7

We next asked what mechanism might underlie the increase in lysosomal activity induced by USP7 loss of function. MiTF family proteins, such as TFEB and TFE3, are transcription factors that regulate autophagy and lysosomal biogenesis/activity [9–11], raising the possibility that TFEB/TFE3 act downstream of USP7 to regulate the lysosomal pathway. TFEB/TFE3 target genes share a consensus motif termed CLEAR (clustered lysosomal expression and regulation), and TFEB/TFE3 target gene sets curated from GSEA annotations were used for correlation analysis of both proteomic and transcriptomic datasets [37]. TFEB/TFE3 target genes were more strongly enriched in USP7-KO cells with catalytically-dead USP7-C223A or empty vector than in WT USP7 rescue cells (Figure 4A and Figure S4A), indicating that elevated TFEB/TFE3 activity contributes to increased transcription and protein expression of their downstream targets in cells lacking USP7 catalytic activity.

**Figure 4.**
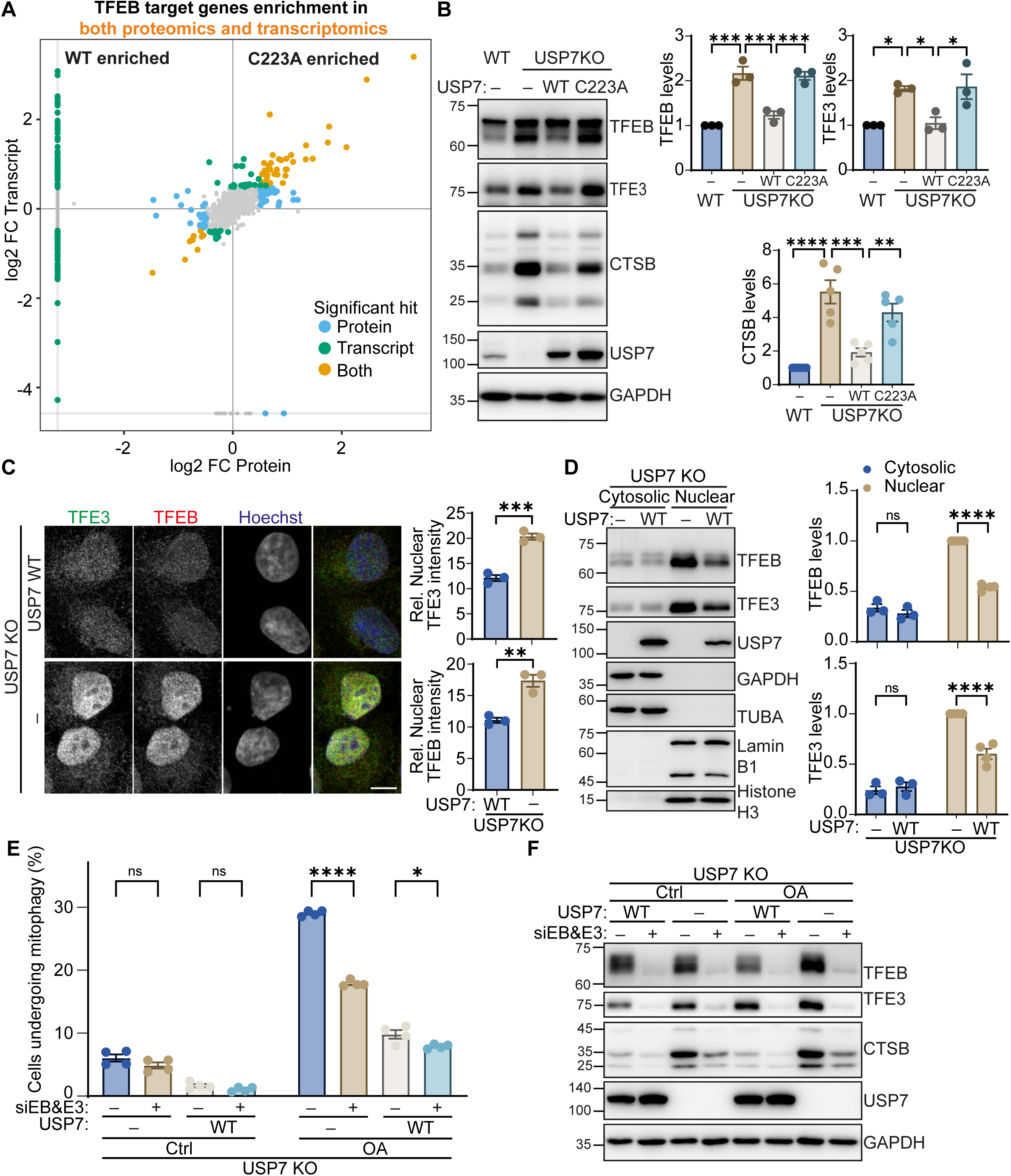
Loss of USP7 function activates the TFEB/TFE3 pathway to promote mitophagy. (**A**) Integrated correlation analysis of proteomic and transcriptomic changes in TFEB target genes between USP7-C223A and WT USP7 rescue cells. Proteomic and transcriptomic datasets were plotted together, using WT USP7 rescue cells as the reference control. Thresholds were set at FC = 1.4 and FDR (adjusted p value) = 0.05. Orange dots indicate genes significantly altered at both the protein and mRNA levels, blue dots indicate changes detected only at the protein level, and green dots indicate changes detected only at the mRNA level. (**B**) USP7 negatively regulates TFEB, TFE3, and CTSB expression. U2OS WT or USP7-KO cells rescued with empty vector (–), WT USP7, or catalytically dead USP7-C223A were analyzed by western blotting for TFEB, TFE3, and CTSB expression. Data are shown as mean ± SEM (n=3 for TFEB and TFE3, and n=5 for CTSB), significance calculated using one-way ANOVA followed by Tukey’s multiple comparisons test. (**C**) Immunofluorescence analysis demonstrating enhanced nuclear localization of TFEB and TFE3 in USP7-deficient cells. USP7-KO cells rescued with empty vector (–) or WT USP7 were co-stained with anti-TFEB (mouse), anti-TFE3 (rabbit), and Hoechst nuclear counterstaining. Confocal images were quantified using a Fiji macro to distinguish nuclear and cytoplasmic fluorescence signals. Scale bar, 10 μm. Data are shown as mean ± SEM (n=3 for Cytosolic, n=4 for Nuclear), significance calculated using unpaired t test. (**D**) Cytoplasmic–nuclear fractionation confirming increased nuclear enrichment of TFEB and TFE3 in USP7-deficient cells. USP7-KO cells rescued with empty vector (–) or WT USP7 were subjected to cytoplasmic–nuclear fractionation followed by western blot analysis. Data are shown as mean ± SEM (n=4), significance calculated using two-way ANOVA followed by Tukey’s multiple comparisons test. (**E and F**) TFEB and TFE3 knockdown suppresses O/A-induced mitophagy preferentially in USP7-deficient cells. USP7-KO cells rescued with empty vector (–) or WT USP7 expressing the mito-QC reporter were reversely transfected with siRNAs targeting TFEB (10 nM) and TFE3 (10 nM), or non-targeting control siRNA (20 nM total). Medium was replaced 16 h after transfection, and cells were treated with O/A for 24 h after 48 h of siRNA transfection. Cells were subsequently analyzed for mitophagy by flow cytometry (E) or lysed in RIPA buffer for western blot analysis (F). Data are shown as mean ± SEM (n=4), significance calculated using two-way ANOVA followed by Tukey’s multiple comparisons test. For all experiments, statistical significance is indicated as follows: *p < 0.05, **p < 0.01, ***p < 0.001, ****p < 0.0001; ns, not significant.

As MiTF family proteins are highly conserved, mass spectrometry did not detect obvious changes in TFEB/TFE3 protein abundance, likely because many peptide sequences are shared among MiTF family members [38]. Therefore, specific antibodies were used to examine TFEB and TFE3 expression and the following localization. Interestingly, western blot analysis showed that the lower migrating band of TFEB, corresponding to the activated/nuclear form [39,40], as well as total TFE3 levels, were increased in USP7-KO cells rescued with empty vector or catalytically-dead USP7-C223A, which was accompanied by elevated expression of CTSB, a known TFEB/TFE3 target gene (Figure 4B) [41].

As TFEB/TFE3 transcriptional activity occurs in the nucleus, we examined their subcellular localization. Immunostaining with antibodies to either TFEB or TFE3 revealed increased nuclear localization of both family members in USP7-KO cells rescued with empty vector compared with WT USP7 rescue cells (Figure 4C). As a positive control for the antibodies, inhibition of mTOR with Torin 1 also caused an increase in nuclear TFEB/TFE3 staining (Figure S4B and S4C), consistent with previously published work [9]. Likewise, cytoplasmic/nuclear fractionation further confirmed increased nuclear enrichment of TFEB/TFE3 in USP7-KO cells relative to USP7-expressing cells (Figure 4D). In addition, treatment with the USP7 inhibitor FT671 also increased nuclear TFEB/TFE3 levels in WT cells (Figure S4D).

Functionally, to link USP7 deficiency-induced mitophagy to TFEB/TFE3 activity, siRNA-mediated knockdown of TFEB and TFE3 was performed prior to mitophagy analysis. However, individual knockdown of either TFEB or TFE3 alone did not significantly alter expression of the TFEB/TFE3 target gene CTSB, despite efficient knockdown (Figure S4E). As TFEB and TFE3 can functionally compensate for each other, individual knockdown was likely insufficient to suppress downstream target gene transcription [42]. Therefore, simultaneous knockdown of both TFEB and TFE3 was performed, which significantly reduced both mitophagy and CTSB expression (Figure 4E,F), indicating functional compensation between TFEB and TFE3. Notably, combined TFEB/TFE3 knockdown markedly suppressed mitochondria damage-induced mitophagy in USP7-KO cells, whereas only a modest effect was observed in WT USP7 rescue cells (Figure 4E). This is consistent with previous reports showing that TFEB/TFE3/MITF triple knockout only mildly reduced O/A-induced mitophagy in WT cells [12].

### USP7 loss of function compromises mitochondrial function

As combined TFEB/TFE3 knockdown preferentially antagonized mitochondria damage-induced mitophagy in USP7 KO rather than WT expressing cells, we hypothesized that mitochondria in USP7-deficient cells may already exist in a primed or dysfunctional state. During routine cell culture, we observed that the phenol red pH indicator present in the culture medium of USP7-KO cells became markedly yellow compared with WT USP7 rescue cells, indicating acidification of the medium, potentially due to increased lactate production from enhanced glycolysis [43]. To test this, USP7-KO cells rescued with empty vector or WT USP7 were cultured in either complete glucose-containing medium or galactose medium, in which cells are forced to rely predominantly on mitochondrial OXPHOS for ATP production [44]. Interestingly, only the glucose- rather than galactose-containing medium from USP7-KO cells became visibly yellow and exhibited reduced pH values (Figure S5A). Consistently, medium pH was also reduced in non-tumor HEK293FT cells treated with FT671 (Figure S5B). Together, these observations suggested that mitochondrial function could be impaired in USP7-deficient cells, leading to metabolic reprogramming from OXPHOS toward glycolysis as a compensatory survival strategy.

As MitoTracker Green labels total mitochondria, while MitoTracker Deep Red preferentially labels actively respiring mitochondria, their combined use can identify dysfunctional mitochondria. Indeed, high MitoTracker Green and low MitoTracker Deep Red fluorescence indicate preserved mitochondrial mass but reduced mitochondrial membrane potential, which can be quantified using flow cytometry [45,46]. This demonstrated that under both basal conditions and O/A treatment, the proportion of dysfunctional mitochondria in USP7-KO cells rescued with empty vector or USP7-C223A was enhanced compared to WT USP7 expressing cells (Figure 5A). Upon mitochondrial depolarization induced mitochondrial dysfunction and mitophagy initiation, the kinase PINK1 accumulates on the outer membrane of depolarized mitochondria, leading to increased phosphorylation of ubiquitin at Ser65 [47–49]. We therefore examined whether USP7 deficiency influences PINK1 accumulation and activity. Consistent with the increased mitochondrial dysfunction observed in USP7-KO cells rescued with empty vector or USP7-C223A, both PINK1 protein levels and phospho-ubiquitin Ser65 levels were markedly increased (Figure 5B).

**Figure 5.**
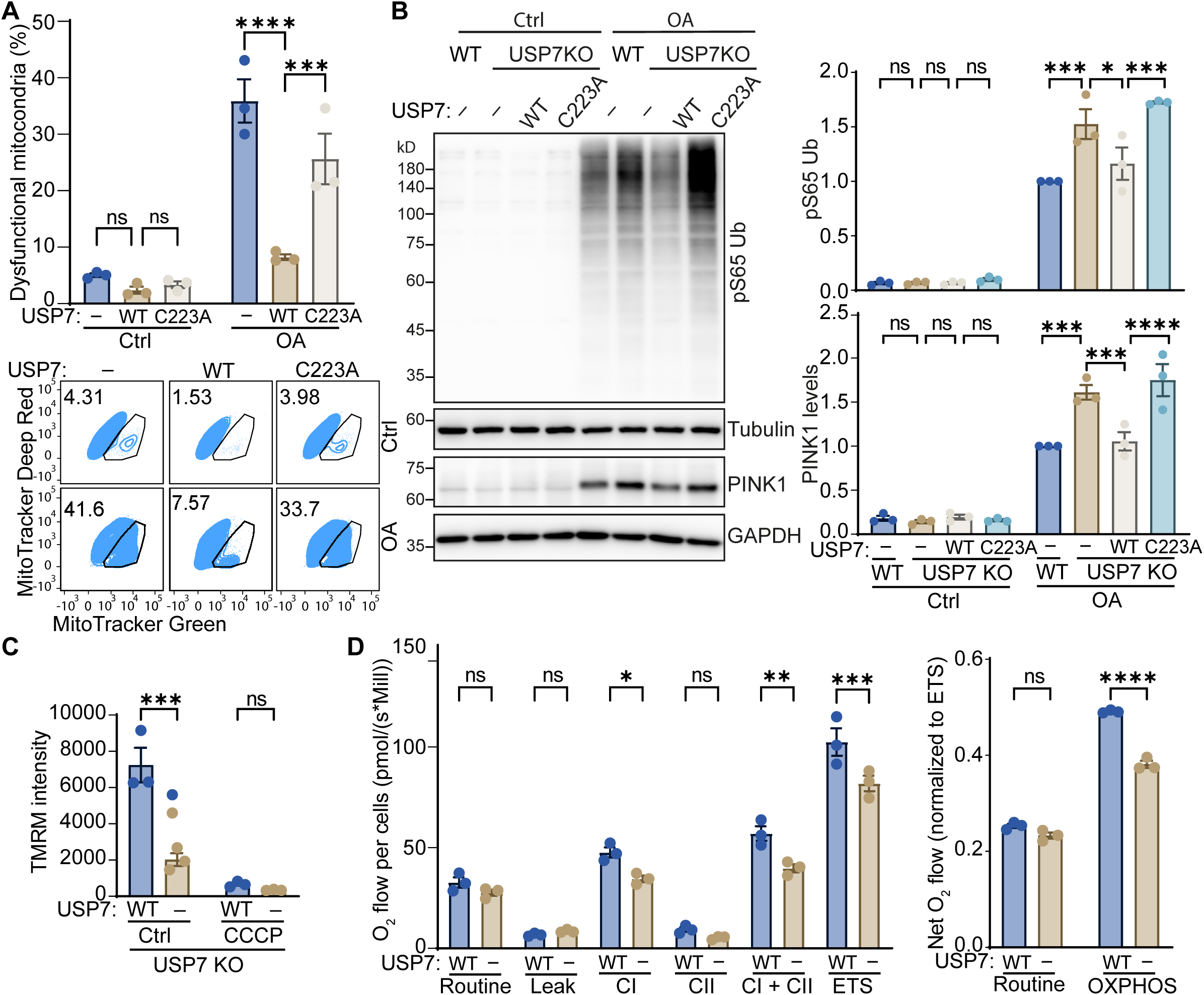
Mitochondrial function is regulated by USP7. (**A**) USP7 knockout increases O/A-induced mitochondrial dysfunction. U2OS USP7-KO cells with empty vector (–), WT USP7, or catalytic-dead USP7-C223A mutant were stained with MitoTracker Deep Red and MitoTracker Green following O/A treatment for 4 h. Mitochondrial dysfunction was assessed by flow cytometry based on the appearance of a distinct population with decreased MitoTracker staining intensity. Data are shown as mean ± SEM (n=3), significance calculated using two-way ANOVA followed by Tukey’s multiple comparisons test. (**B**) Loss of USP7 function increases PINK1 and phospho-ubiquitin (Ser65) levels. U2OS WT or USP7-KO cells with empty vector (–), WT USP7, or catalytic-dead USP7-C223A mutant were treated with O/A for 24 h prior to western blot analysis. Data are shown as mean ± SEM (n=3), significance calculated using two-way ANOVA followed by Tukey’s multiple comparisons test. (**C**) USP7 deficiency decreases mitochondrial membrane potential. U2OS USP7-KO cells with empty vector (–) or WT USP7 were stained with 20 nM TMRM prior to flow cytometry analysis of mitochondrial membrane potential. Data are shown as mean ± SEM (n=3), significance calculated using two-way ANOVA followed by Šídák’s multiple comparisons test. (**D**) Mitochondrial respiration is reduced in USP7-deficient cells. U2OS USP7-KO cells with empty vector (–) or WT USP7 were collected, counted to ensure equivalent cell density (about 1 million cells), and subjected to high-resolution respirometry analysis using the Oxygraph system. Data are shown as mean ± SEM (n=3), significance calculated using two-way ANOVA followed by Šídák’s multiple comparisons test. For all experiments, statistical significance is indicated as follows: *p < 0.05, **p < 0.01, ***p < 0.001, ****p < 0.0001; ns, not significant.

Given the accumulation of dysfunctional mitochondria and elevated PINK1 activity, we next examined mitochondrial membrane potential, which is essential for maintaining mitochondrial proton gradients and normal mitochondrial function [50]. TMRM selectively accumulates in the mitochondrial matrix in a membrane potential-dependent manner and is markedly reduced following CCCP-induced mitochondrial depolarization [51]. As expected, CCCP treatment reduced TMRM fluorescence to minimal levels and was used as a positive control. Under basal conditions, TMRM intensity was significantly lower in USP7-KO cells compared with WT USP7 rescue cells (Figure 5C), consistent with the observed mitochondrial dysfunction and increased PINK1 activation (Figure 5A,B). Similarly, FT671 treatment reduced TMRM intensity in WT USP7-expressing cells but not in USP7 KO cells (Figure S5C). Interestingly, simultaneous TFEB/TFE3 knockdown did not affect TMRM intensity in either WT vs. KO USP7 cells, indicating that TFEB/TFE3 activation and mitochondrial membrane depolarization represent two parallel pathways downstream of USP7 loss (Figure S5D). Collectively, these data demonstrate that USP7 deficiency induces mitochondrial membrane depolarization.

A disruption in mitochondrial membrane potential implies that mitochondrial respiratory capacity will also be impaired and to assess this, high-resolution respirometry was performed. Consistent with mitochondrial dysfunction, complex I- and complex II-coupled respiration, and net oxygen flux were all reduced in USP7-KO cells compared with WT USP7 expressing cells (Figure 5D).

Taken together, these findings demonstrate that USP7 deficiency induces mitochondrial membrane depolarization and impairs mitochondrial respiratory capacity, thereby promoting mitochondrial dysfunction.

### MRPL36 links USP7 to complex IV subunit abundance and mitophagy

Next, we explored the mechanism connecting USP7 loss, mitochondrial dysfunction, and the resulting mitophagy initiation. Based on the observed decrease in mitochondrial respiratory capacity and membrane potential, we hypothesized that mitochondrial electron transport chain complexes may represent upstream events compromised by USP7 deficiency. We therefore revisited the proteomic and transcriptomic datasets. Interestingly, the protein levels of MT-CO2 and MT-CO1, which are mtDNA-encoded core subunits of mitochondrial complex IV [7], were reduced in USP7-KO cells rescued with empty vector or USP7-C223A compared with WT USP7 rescue cells (Figure 6A), whereas their mRNA levels remained unchanged (Figure S6A). Western blot analysis further validated the mass spectrometry data, showing that MT-CO2 and MT-CO1 protein levels were decreased in USP7-KO cells rescued with empty vector or USP7-C223A, while other mitochondrial proteins, including COXIV, ATPB, and TFAM, were largely unchanged (Figure 6B). Inspection of the proteomic dataset showed that the reduction was not uniform across mtDNA-encoded proteins: of the eight quantified, MT-ND1 and MT-CYB were not significantly changed in either USP7-deficient line (Table S2). In contrast, five nuclear-encoded complex IV subunits (COX5B, COX6B1, COX6C, COX7A2 and NDUFA4) were reduced by 13-28%, although COX4I1 was unchanged, in agreement with Figure 6B. Loss of USP7 function therefore preferentially lowers the abundance of complex IV.

**Figure 6.**
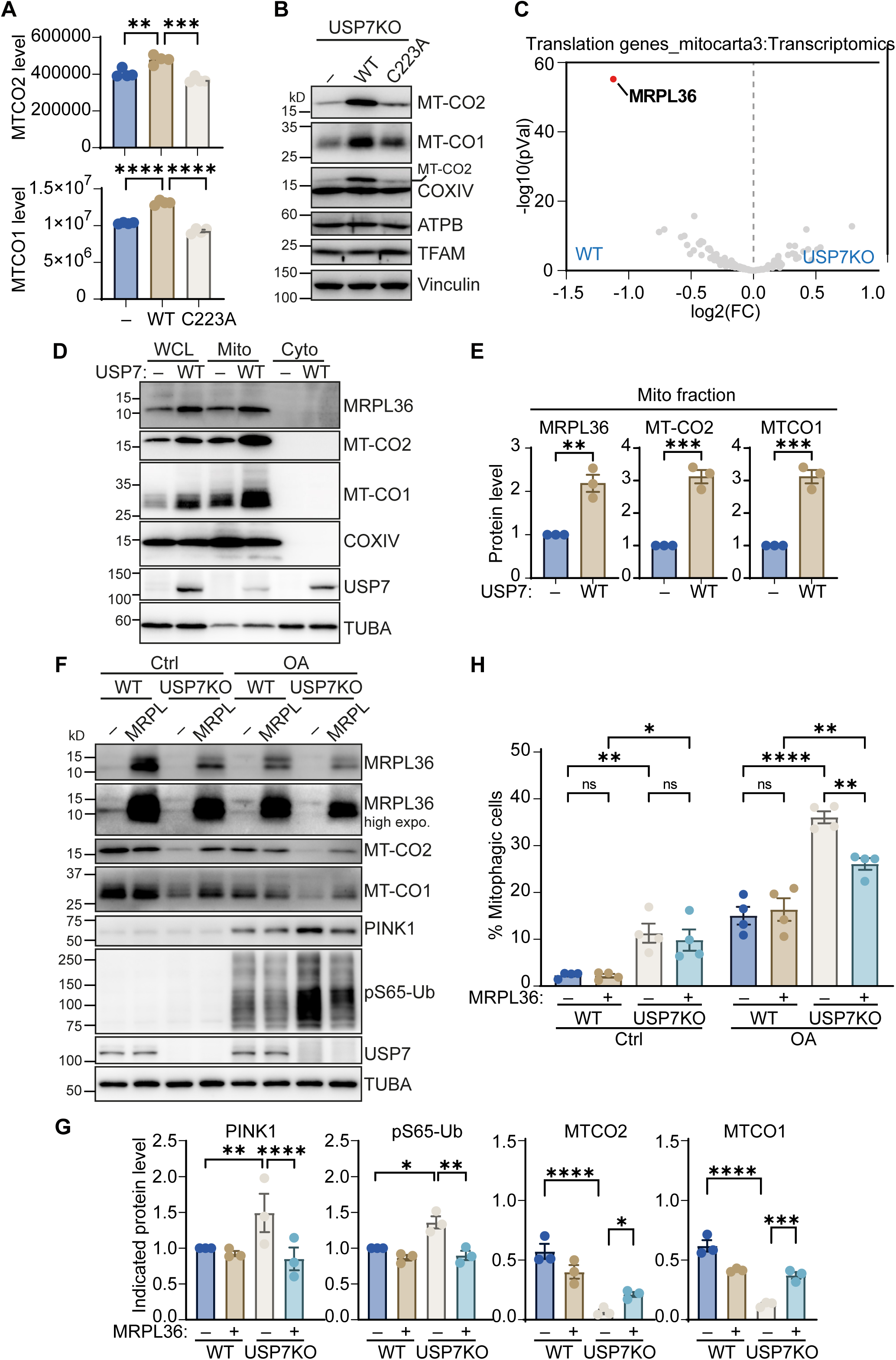
The mitochondrial ribosomal large subunit protein MRPL36 contributes USP7-regulated mitophagy. (**A**) MT-CO2 and MT-CO1 protein levels positively correlate with USP7 activity. MT-CO2 and MT-CO1 signals identified from mass spectrometry datasets obtained from USP7-KO cells rescued with empty vector (–), WT USP7, or USP7-C223A were quantified. Data are shown as mean ± SEM (n=4), significance calculated using one-way ANOVA followed by Tukey’s multiple comparisons test. (**B**) Validation of MT-CO2 and MT-CO1 protein levels by western blotting. USP7-KO cells rescued with empty vector (–), WT USP7, or USP7-C223A were subjected to western blot analysis. (**C**) MRPL36 is the most downregulated transcript among mitochondrial translation-related genes. Based on transcriptomic analysis and using USP7-KO cells rescued with WT USP7 as control, MRPL36 was identified as the top significantly downregulated gene in USP7-KO cells rescued with empty vector (–) among mitochondrial translation-related genes, using the mitochondrial translation gene set from MitoCarta3.0. (**D and E**) Mitochondrial fractionation confirms mitochondrial localization and enrichment of MRPL36 in WT USP7 rescue cells, consistent with MT-CO2 and MT-CO1 expression. USP7-KO cells rescued with empty vector (–) or WT USP7 were subjected to mitochondrial fractionation, and the resulting fractions were analyzed by western blotting. WCL, whole-cell lysate; Mito, mitochondrial fraction; Cyto, cytosolic. Data are shown as mean ± SEM (n=3), significance calculated using unpaired t test. (**F and G**) MRPL36 overexpression restores MT-CO2/MT-CO1 levels and suppresses PINK1 and phospho-ubiquitin Ser65 accumulation following O/A treatment. U2OS WT or USP7-KO cells reconstituted with empty vector (–) or MRPL36 were treated with O/A for 24 h prior to western blot analysis. Data are shown as mean ± SEM (n=3), significance calculated using two-way ANOVA followed by Tukey’s multiple comparisons test. (**H**) MRPL36 overexpression suppresses mitophagy in USP7-deficient cells. U2OS WT or USP7-KO mito-QC cells with empty vector (–) or MRPL36 were treated with O/A for 24 h prior to mitophagy analysis by flow cytometry. Data are shown as mean ± SEM (n=4), significance calculated using two-way ANOVA followed by Tukey’s multiple comparisons test. For all experiments, statistical significance is indicated as follows: *p < 0.05, **p < 0.01, ***p < 0.001, ****p < 0.0001; ns, not significant.

As protein turnover pathways could potentially regulate MT-CO2/MT-CO1 abundance, USP7-KO cells rescued with empty vector, WT USP7, or USP7-C223A were treated with the lysosomal inhibitor Bafilomycin A1, the proteasome inhibitor MG-132, or short-term FT671 treatment to exclude the possibility that MT-CO2/MT-CO1 are direct USP7 substrates. None of these treatments restored MT-CO2/MT-CO1 protein levels in USP7-KO or USP7-C223A (Figure S6B). Together with the unchanged mRNA levels, these findings suggest that proteasomal or lysosomal degradation is unlikely to account for the MT-CO2/MT-CO1 reduction, raising the possibility that the synthesis of these subunits, or their stability within mitochondria, is impaired.

Interestingly, transcriptomic analysis revealed that the mRNA level of the mitochondrial ribosomal large subunit protein MRPL36 [52], which in yeast is needed for mitochondrial translation to generate assembly-competent products [53], was significantly decreased in USP7-KO cells compared with WT USP7 rescue cells (Figure 6C), although MRPL36 protein was not detected in the proteomics dataset. To validate MRPL36 expression and its mitochondrial localization, mitochondrial fractionation experiments were performed. As expected, mitochondrial proteins were enriched in the mitochondrial fraction. Consistent with the transcriptomic data, MRPL36 protein levels were reduced in USP7-KO cells, as were MT-CO1 and MT-CO2 levels, whereas COXIV levels remained unchanged (Figure 6D,E).

To determine whether reduced MRPL36 expression contributes to the loss of MT-CO2 and MT-CO1 in USP7-deficient cells, MRPL36-overexpressing cell lines were generated in WT and USP7-KO backgrounds. Importantly, overexpression of MRPL36 in USP7 KO cells (but not WT cells) restored MT-CO2 and MT-CO1 to levels comparable to that of WT (Figure 6F,G). Furthermore, MRPL36 overexpression significantly suppressed O/A-induced mitophagy specifically in USP7-KO cells but not WT cells (Figure 6H). Therefore, these findings indicate that reduced expression of the mitochondrial ribosomal large subunit protein MRPL36 limits MT-CO2 and MT-CO1 abundance in USP7-deficient cells and contributes to the enhanced mitophagy induced by USP7 deficiency. Consistent with loss of mtDNA-encoded subunits being sufficient to activate PINK1, treatment with the mitochondrial translation inhibitor chloramphenicol [54] reduced MT-CO2/MT-CO1 protein levels and increased PINK1 and phospho-ubiquitin Ser65 levels (Figure S6C).

### USP7 inhibition enhances mitophagy in vivo and ex vivo

To investigate the biological significance of USP7-regulated mitophagy, the USP7 inhibitor FT671 was evaluated in vivo using mito-QC mice [15]. Two-month-old mito-QC mice were treated with FT671 (100 mg/kg) for 5 consecutive days prior to tissue harvesting and subsequent mitophagy analyses. As our cell-based data showed that loss of USP7 enhances PINK1 activity, we analysed mitophagy in skeletal muscle as previous work demonstrated that PINK1-dependent mitophagy is evident in this tissue under basal conditions [55]. We found that that mitophagy was significantly enhanced in the gastrocnemius skeletal muscle following FT671 treatment (Figure 7A). As endogenous PINK1 is notoriously difficult to detect in mouse tissue [34], we were unable to confirm that PINK1 levels were stabilized, however we were able to confirm that USP7 inhibition activated the TFEB pathway in muscle, as observed by increased mobility of TFEB by SDS-PAGE/western blotting and increased CTSB levels, consistent with our cell-based data (Figure 7B). Likewise, USP7 inhibition was further confirmed by loss of its substrate MDM2 and even USP7 itself (Figure 7B), as has been observed previously [33].

**Figure 7.**
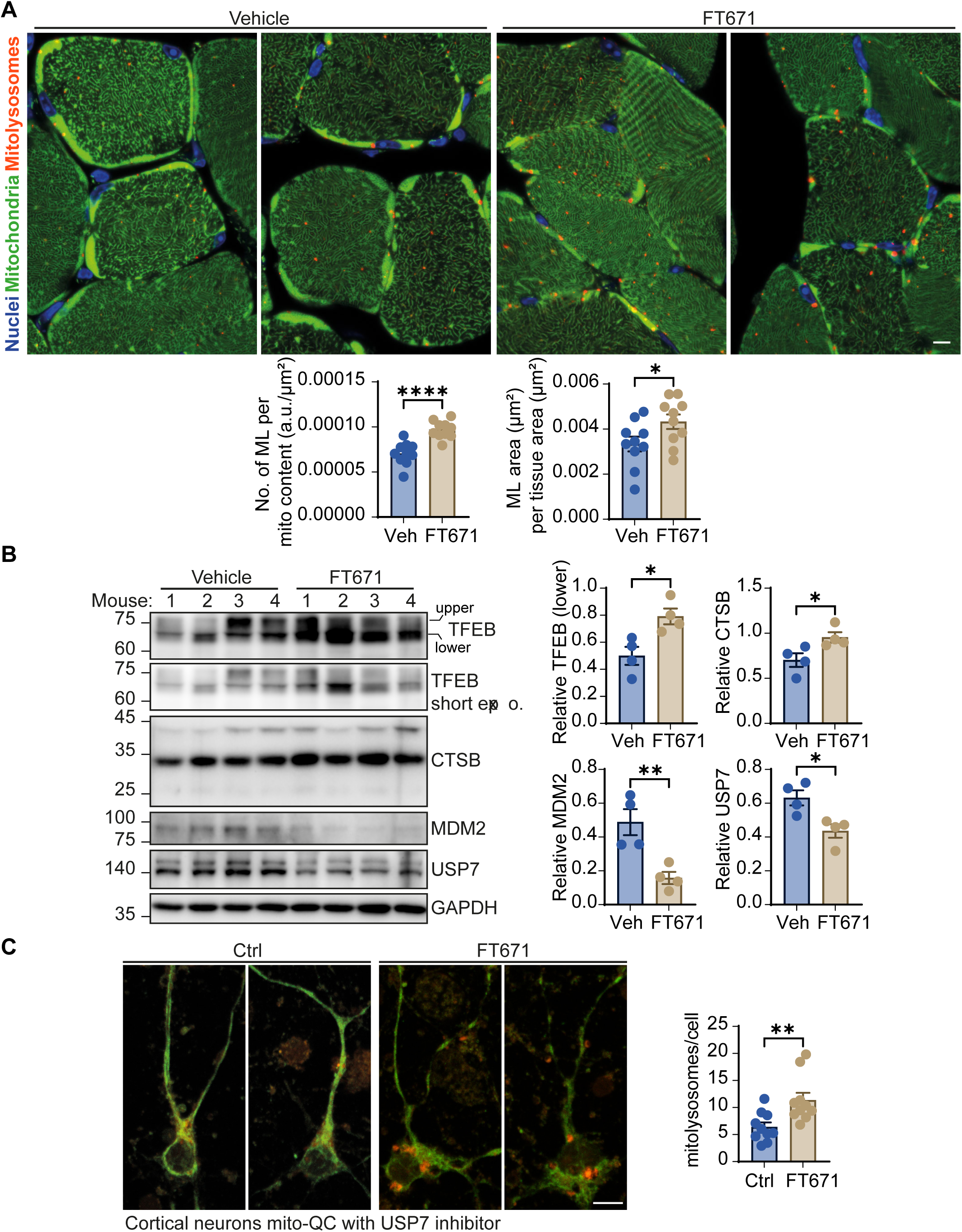
Pharmacological inhibition of USP7 enhances mitophagy in mouse skeletal muscle and cortical neurons. (**A**) FT671 enhances mitophagy in skeletal muscle. mitoQC reporter mice were treated with FT671 for 5 consecutive days prior to sacrifice. Skeletal muscle tissues were fixed with PFA, embedded in O.C.T., sectioned, counterstained with Hoechst, imaged by confocal microscopy, and quantified using Volocity software. Data are shown as mean ± SEM (n=10), significance calculated using unpaired t test. (**B**) FT671 inhibits USP7 activity and enhances TFEB pathway activation in skeletal muscle. Skeletal muscle tissues from two male and two female mice treated with vehicle or FT671 were collected, snap-frozen in liquid nitrogen, mechanically homogenized, and lysed in RIPA buffer (approximately 40 mg tissue per 400 μL RIPA). Protein concentrations were quantified by BCA assay prior to western blot analysis. Data are shown as mean ± SEM (n=4), significance calculated using unpaired t test. (**C**) FT671 enhances mitophagy in primary cortical neurons. Cortical progenitor cells were isolated from 10 mito-QC mouse embryos at day E16.5 mito-QC and cultured on poly-L-lysine-coated coverslips. Twenty days after isolation, neurons were treated with FT671 (1 μM) for 24 h prior to PFA fixation and confocal imaging. Scale bar, 10 μm. Data are shown as mean ± SEM (n=10), significance calculated using unpaired t test. For all experiments, statistical significance is indicated as follows: *p < 0.05, **p < 0.01, ****p < 0.0001; ns, not significant.

Given that mutations in PINK1 lead to early onset Parkinson’s disease [56], we were interested to see if USP7 inhibition could impact mitophagy in the brain. However, we were unable to detect any changes in this organ (Figure S7), implying that FT671 may not efficiently cross the blood-brain barrier. Therefore, to determine if this USP7-dependent mitophagy pathway is evident in neurons, we established primary cortical neuron cultures derived from embryonic day 16.5 mito-QC mouse embryos. Upon treatment with FT671 we observed markedly enhanced mitolysosome levels in these cultures, suggesting that USP7 inhibition has the potential to induce mitophagy in neuronal contexts (Figure 7C). Together, these data demonstrate that loss of USP7 function enhances mitophagy and this pathway is conserved across multiple cell types as well as in vivo.

## Discussion

Ubiquitylation signaling plays a central role in mitophagy regulation, and in this study we identify the DUB USP7 as a negative regulator of mitophagy through coordination of TFEB/TFE3-mediated lysosomal activation and an MRPL36-dependent loss of mtDNA-encoded complex IV subunits. These findings provide a framework linking lysosomal activation and mitochondrial dysfunction to mitophagy regulation. Importantly, our data suggest that mitophagy can be enhanced through two complementary routes: increasing lysosomal degradative capacity while simultaneously impairing mitochondrial function through reduced abundance of respiratory complex IV.

These findings also highlight a potential therapeutic strategy for enhancing mitophagy in diseases characterized by defective mitochondrial clearance, such as Parkinson’s disease and other neurodegenerative disorders [57]. Though whether USP7 itself is a promising target remains to be determined, especially given our data showing that it triggers mitophagy in part through disruption of mitochondrial respiratory function. However, USP7 has been widely studied as a potential cancer therapeutic target, through the MDM2–p53 axis. Pharmacological inhibition of USP7 can destabilize MDM2, activate p53, and suppress cancer cell proliferation or induce cell death [33]. It is also possible that enhanced mitophagy could also influence these aspects.

Mutations in USP7 cause Hao-Fountain syndrome, a neurodevelopmental disorder associated with developmental delay, autism spectrum disorder, and behavioral abnormalities [31,58–62]. Previous studies here have linked USP7 dysfunction to defects in endocytic sorting and neuronal development [31]. The findings in our present work suggest that mitochondrial dysfunction and altered mitophagy may also contribute to the pathological consequences of USP7 deficiency in Hao-Fountain syndrome.

A recent study also reported that cardiac-specific USP7 knockout in mouse induces mitochondrial dysfunction and proposed PGC1β as a USP7 substrate involved in mitochondrial regulation [63]. Although we similarly observed mitochondrial dysfunction following USP7 loss of function, the mechanisms identified in our study appear to be different. USP7 loss of function decreased mitochondrial membrane potential and mitochondrial respiration. USP7 loss reduced expression of the mitochondrial ribosomal large subunit protein MRPL36 and lowered the abundance of the mtDNA-encoded complex IV subunits MT-CO2 and MT-CO1 without changing their mRNA levels. As MT-CO2 and MT-CO1 are essential for proton pumping and maintenance of mitochondrial membrane potential, their reduction likely contributes directly to the mitochondrial dysfunction observed in USP7-deficient cells. Re-expression of MRPL36 restored MT-CO2 and MT-CO1 levels and suppressed mitophagy in USP7-KO cells, placing MRPL36 downstream of USP7 in this pathway.

Our proteomic data indicate, however, that this defect is selective for complex IV and does not reflect a general failure of mitochondrial translation. Of the eight mtDNA-encoded proteins quantified, MT-CO1 and MT-CO2 were the most reduced (16–29% across the two USP7-deficient lines), MT-ND4 and MT-ATP8 were reduced to a lesser extent (12–18%), MT-ND2 and MT-ND5 were reduced only in USP7-C223A cells (11% and 15%), and MT-ND1 and MT-CYB were not significantly changed in either line (Table S2). Several nuclear-encoded complex IV subunits (COX5B, COX6B1, COX6C, COX7A2 and NDUFA4) were reduced to a similar degree (13– 28%), although their synthesis does not depend on the mitoribosome, whereas none of the 81 mitoribosomal proteins detected was appreciably reduced. Together, these observations show that the abundance of complex IV is lowered when USP7 is inactive. This would be consistent with the proposed role of yeast Mrpl36 in generating assembly-competent translation products [53], but it could equally arise from impaired assembly or stability of complex IV. We note that MRPL36 protein was not detected in the proteomic dataset, and that we did not measure mitochondrial protein synthesis directly. Chloramphenicol inhibits mitochondrial translation globally and therefore does not distinguish between these possibilities. Metabolic labelling of mitochondrial translation products, together with analysis of complex IV assembly, will be needed to establish at which step USP7 loss acts and why complex IV is preferentially affected.

As master regulators of lysosomal biogenesis and autophagy, TFEB and TFE3 are dynamically regulated at multiple levels [64–69]. USP7 loss of function increased nuclear-localized TFEB/TFE3 and enhanced a subset of lysosome-related transcripts; however, the underlying mechanism remains unresolved. Transcriptomic analyses showed that TFEB and TFE3 mRNA levels were not significantly altered following USP7 loss, suggesting that post-translational mechanisms primarily contribute to TFEB/TFE3 activation in this context. We do note that USP7 has been reported to directly deubiquitylate and stabilize TFEB [70], which contrasts with our observations where USP7 knockout or inhibition increased TFEB abundance and/or activity across the cell lines and primary tissue examined. These findings may reflect context-dependent regulation, in which indirect effects of USP7 loss could outweigh its direct effects on TFEB. A precedent is the USP7–p53 axis: although p53 is a direct USP7 substrate [71], USP7 knockdown was shown to decrease endogenous p53 in HeLa cells, where the MDM2-dependent pathway of p53 ubiquitination is inactive, whereas USP7 knockdown increased p53 in U2OS cells through destabilization of MDM2 [72]. USP7 knockout and pharmacological inhibition have likewise been shown to stabilize and activate p53 [33,73]. Thus, direct substrate stabilization by USP7 does not necessarily predict the net response to its loss or inhibition, providing a precedent for the apparently opposing effects on TFEB. Additionally, we also demonstrated an effect on the closely related family member TFE3, which could also help explain the differences.

Although our data identify TFEB/TFE3 and MRPL36 as key downstream mediators of USP7-regulated mitophagy, the direct molecular mechanisms linking USP7 to TFEB/TFE3 activation or MRPL36 transcription remain unresolved. Our datasets revealed large-scale changes occurring at both the transcriptomic and proteomic levels, implying that USP7 loss influences many cellular pathways. Indeed, USP7 can directly target many distinct E3 ligases [74], including those that influence epigenetic gene regulation [75,76]. Our initial attempts to explore known downstream targets of USP7 have so far failed to reveal a direct link to either TFEB/TFE or MRPL36 regulation. We note that MDM2, a well-characterized USP7 substrate [33,72], was among the strongest hits in our siRNA screen (Table S1) and was reduced approximately twofold in USP7-deficient cells (Table S2), accompanied by a modest induction of p53 target genes (Table S3). As p53 has been shown to promote TFEB and TFE3 activation in response to DNA damage [77], these observations suggest that MDM2–p53 signaling may contribute to the lysosomal activation in USP7-deficient cells. More generally, we currently favor a hypothesis that mitophagy in this instance is regulated through convergent effects on multiple ubiquitylation-dependent pathways rather than through a single downstream USP7 substrate.

In summary, an siRNA screen targeting 836 human E3 ligases and DUBs in a Parkin-independent ARPE-19 mito-QC model identified USP7 as a negative regulator of mitophagy, in which USP7 knockdown enhanced mitophagy (Figure 8, left). Mechanistically, USP7 loss of function promotes mitophagy through activation of the TFEB/TFE3-dependent lysosomal program and through an MRPL36-dependent reduction of the mtDNA-encoded complex IV subunits MT-CO2 and MT-CO1, which is associated with mitochondrial dysfunction (Figure 8, middle). Furthermore, pharmacological inhibition of USP7 by FT671 enhances mitophagy in vivo in mito-QC mouse skeletal muscle and ex vivo in primary cortical neurons derived from mito-QC mice (Figure 8, right).

**Figure 8.**
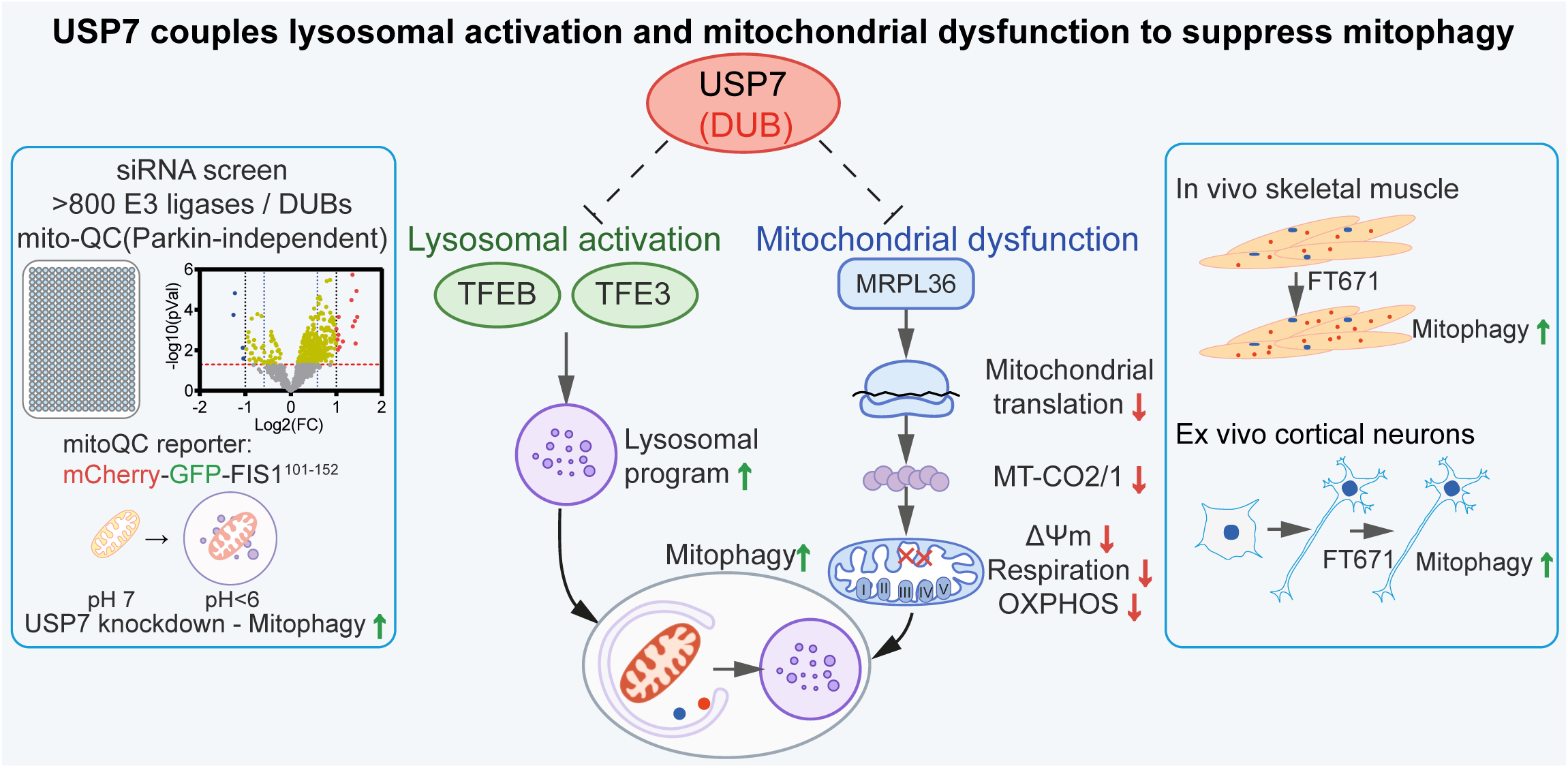
Working model. Loss of USP7 leads to mitochondrial dysfunction and increased lysosomal activity.

Together, our findings identify USP7 as a mitochondrial quality control coordinator linking mitochondrial homeostasis to the autophagy-lysosome pathway. Loss of USP7 favors mitophagy by promoting accumulation of primed/dysfunctional mitochondria while simultaneously enhancing lysosomal degradative capacity. These findings provide a framework indicating that mitochondrial dysfunction and lysosomal adaptation can be coordinated to enhance mitophagy.

## Materials and methods

### Antibodies and reagents

The primary antibodies used were: LC3 A/B (Cell Signaling Technology, 4108S, 1:1000 for WB), COXIV (Cell Signaling Technology, 4850S, 1:1000 for WB), phospho-Ubiquitin (Ser65) (Cell Signaling Technology, 62802S, 1:1000 for WB), TFEB (Cell Signaling Technology, 91767, 1:1000 for WB, and 1:100 for IF), TFE3 (Cell Signaling Technology, 81744, 1:1000 for WB, and 1:200 for IF), cathepsin B (Cell Signaling Technology, 31718s, 1:1000 for WB), Lamin B1 (Cell Signaling Technology, 13435, 1:1000 for WB), PINK1 (Cell Signaling Technology, 6946T, 1:1000 for WB), COX1/MT-CO1 (Cell Signaling Technology, 55159, 1:1000 for WB), COX2/MT-CO2 (Cell Signaling Technology, 50003, 1:1000 for WB), Histone H3 (Cell Signaling Technology, 4499S, 1:1000 for WB), USP7 (MRC PPU Reagents and Services, University of Dundee, S478C, 1:500 for WB), TRIM27 (MRC PPU Reagents and Services, University of Dundee, S505C, 1:500 for WB), vinculin (Abcam, ab129002, 1:10000 for WB), ATPB (Abcam, ab14730, 1:1000 for WB), MDM2 (Abcam, ab259265, 1:1000 for WB), MRPL36/BRIP1 (Abcam, ab126517, 1:1000 for WB), mtTFA/TFAM (Abcam, ab131607, 1:1000 for WB), TFEB (Proteintech, 13372-1-AP, 1:1000 for WB in mouse tissue), GAPDH (Proteintech, 60004-1-Ig, 1:10000 for WB), α-Tubulin/TUBA (Proteintech, 66031-1-Ig, 1:10000 for WB), LAMP1 (Santa Cruz, sc-20011, 1:1000 for WB, 1:500 for IF), Parkin (Santa Cruz, sc-32282, 1:2000 for WB), OPA1 (BD Biosciences, 612606, 1:1000 for WB), ubiquitin (FK2) (Enzo life sciences, BMLPW8810-0, 1:1000 for WB), and Calbindin-D28k (Swant, CB38,1:500 for IF). The secondary antibodies used were: goat anti-Rabbit IgG (H+L) HRP (Invitrogen, 31460, 1:5000), goat anti-mouse IgG (H+L) HRP (Invitrogen, 31430, 1:5000) and donkey anti-sheep IgG (H+L) HRP (Invitrogen, A16041, 1:5000), Goat anti-Mouse IgG(H+L) Pacific Blue (Invitrogen, P31582, 1:500), goat anti-Mouse IgG(H+L) Alexa594 (Invitrogen, A-11005, 1:500), goat anti-Rabbit IgG(H+L) Alexa488 (Invitrogen, A11008, 1:500).

MitoTracker Deep Red (Invitrogen, M22426), MitoTracker Green (Invitrogen, M7514), TMRM (Invitrogen, M20036), DQ Red BSA(Invitrogen, D12051), Lipofectamine RNAiMAX (Invitrogen, 13778150) and Lipofectamine 2000 (Invitrogen, 11668019), DMEM, no glucose, no glutamine, no phenol red (Gibco, A1443001), Opti-MEM (Gibco, 31985062), Ponceau S (Sigma, P3504), Carbonyl cyanide 3-chlorophenylhydrazone (CCCP) (Sigma, C2759), Oligomycin A (Sigma, 75351), Antimycin A (Sigma, A8674), D-Galactose (Sigma, G5388-100G), Paraformaldehyde (Sigma, P6148), Bafilomycin A1 (Enzo Life Sciences, BML-CM110).

### USP7 knockout cells and stable cell lines establishment

(1) U2OS cells, cultured in DMEM complete medium (supplemented with 10% (v/v) FBS, 2 mM L-glutamine, 100 U/ml penicillin and 0.1 mg/ml streptomycin), were transfected overnight with pX459 with a gRNA targeting human USP7 (exon 7, GCAGCATAGTGATAAACCTGT, DU74130, MRC PPU Reagents and Services, University of Dundee) using Lipofectamine 2000 and recover for 24 h before puromycin (2 µg/ml) selection for 48 h. Cells are recovered until confluent in 6-well plate and expand for either FACS sorting or manual limiting dilution in 96-well plates containing DMEM supplemented with 20% FBS (2). Single clones from individual wells were harvested in RIPA lysis buffer and denatured in 4x loading buffer. Following brief centrifugation, supernatants were subjected to SDS-PAGE and western blot analysis using anti-USP7 antibody. Resulting USP7 knockout clones were further validated using additional USP7 antibodies and confirmed by sequencing following cloning of PCR-amplified genomic fragments spanning the gRNA-targeted region. (3) USP7 knockout clone N8 was used for the majority of experiments presented in this study. This clone carries a 7-nucleotide deletion (“ATAAACC”) after the first base (G) of the Asp271 codon, resulting in a frameshift mutation that introduces a valine residue followed by a premature stop codon. The USP7 knockout clone C1, which contains a single-base insertion (“C”) leading to a frameshift after Pro273, was used for selected supplementary experiment.

WT or USP7-KO U2OS cells were used for stable cell lines establishment, including pQCXIP empty vector (EV), USP7 WT (NP_003461.2), USP7 C223A catalytic dead mutant, and MRPL36 (NP_115868.1). Briefly, retrovirus was packaged in 293FT cells cultured in DMEM complete medium using 6 µg pQCXIP vector subcloned with empty vector, USP7 WT, USP7 C223A, MRPL36, or pBabe (puromycin resistance/hygromycin resistance)-mitoQC reporter (mCherry-GFP-Fis1^101-152^), together with helper plasmids GAG/POL (3.8 µg) and VSVG (2.2 µg) (Clontech), using 36 µL Lipofectamine 2000. After 48 h, the supernatant was collected and filtered with 0.45 µm syringe filter (Millipore) prior to infection with 10 µg/mL polybrene (Sigma, H9268-5G). Following 48 h of infection, cells were subjected to puromycin (2 µg/mL) selection for 4 days and recovery.

### Immunofluorescence

For mito-QC reporter, U2OS cells with indicated genetic manipulation expressing mito-QC were plated onto coverslips and treated with DMSO or Oligomycin A1(1 µM) and Antimycin A1(1 µM) for 24 h. After twice wash with DPBS (Gibco, #14190-094), cells were subjected to fix with 3.7% PFA (pH 7.0, 200 mM HEPES) for 15 min at room temperature, quench with DMEM (pH7.4, 10 mM HEPES), and mounting with anti-fade Prolong-Diamond (Invitrogen, #P36961). Images were acquired using a Zeiss LSM880 confocal microscope with a 63× objective and processed by Fiji and Adobe PhotoShop. Representative images are shown. Scale bar: 10 µm.

For immunostaining, U2OS cells with indicated genetic manipulation were seeded on coverslips in 24-well plate for 24 h. Cells were fixed with 3.7% PFA (pH 7.0, 200 mM HEPES), permeabilized with 0.3% Triton X-100, and blocked with 1% BSA. Immunostaining was performed using anti-TFE3 (#81744, 1:200, Cell Signaling Technology) and anti-TFEB (#91767, 1:100, Cell Signaling Technology) primary antibodies at 4 °C overnight, followed by fluorescent secondary antibodies (1:500 dilution) for 1 h at room temperature. Nuclei were counterstained with Hoechst 33342, and samples were mounted using Antifade ProLong Glass (#P36984). Images were acquired using a Zeiss LSM880 confocal microscope with a 63× objective and analyzed using Fiji to quantify nuclear TFEB and nuclear TFE3 intensity. Statistical analysis was performed using unpaired t test (n = 3 independent experiments). Scale bar: 10 µm.

### Lysosome labeling with DQ-BSA

Cells were plated in 24-well plate with coverslips or in 6-well plate 24 h prior to DQ Red BSA (10 µg/ml) staining for 2 h. Cells were then washed with DPBS twice and incubated in DMEM complete medium for another 2 h before further analysis. For flow cytometry, cells cultured in 6-well plates were trypsinized and fixed with 3.7% PFA (pH 7.0, 200 mM HEPES) prior to analysis using an LSRFortessa flow cytometer (BD) with the mCherry channel (561 nm excitation). For microscopy, cells grown on coverslips were directly fixed with PFA and co-stained with anti-LAMP1 (Santa Cruz, H4A3, 1:500) followed by Pacific Blue-conjugated anti-mouse secondary antibody.

### Flow cytometry assays

For mitoQC reporter, cells stably expressing mito-QC with the indicated genetic manipulations and treatments were trypsinized and resuspended by DPBS with 2% FBS prior to flow cytometry (LSRFortessa, BD). GFP and mCherry signals were detected using 488 nm and 561 nm excitation lasers, respectively. Data were analysed with FlowJo and quantified by GraphPad Prism.

For TMRM staining, cells with the indicated genetic manipulations and treatments were trypsinized and counted. Equal numbers of cells (∼1 × 10⁵ cells) were stained with 20 nM TMRM in complete DMEM medium on sharker at 37°C for 30 min. As a positive control for mitochondrial membrane depolarization, cells were treated with CCCP (50 μM) for 15 min prior to TMRM staining. Following staining, cells were resuspended in 500 μL ice-cold DPBS containing 2% FBS and analyzed by flow cytometry (LSRFortessa, BD) using the PE channel (561 nm excitation, 586/15 nm emission filter). Mitochondrial membrane potential was quantified using the geometric mean fluorescence intensity (GeoMean) of TMRM.

For MitoTracker Deep Red and Green double staining, cells were treated with DMSO or oligomycin A (1 μM) plus antimycin A (1 μM) for 4 h. Cells were then trypsinized, counted, and equal cell numbers were used for staining. The following controls were included: (1) unstained control, (2) single staining with 50 nM MitoTracker Deep Red or 50 nM MitoTracker Green for compensation, and (3) double staining with 50 nM MitoTracker Deep Red and 50 nM MitoTracker Green for 15 min. Cells were washed once and resuspended in 500 μL DPBS containing 2% FBS prior to flow cytometry (LSRFortessa, BD) analysis. MitoTracker Green and MitoTracker Deep Red signals were detected using 488 nm and 640 nm excitation lasers, respectively. Data were analyzed using FlowJo and quantified using GraphPad Prism.

### Western blotting

Cells were washed three times with ice-cold DPBS and lysed using either IP lysis buffer (50 mM HEPES pH 7.4, 150 mM NaCl, 1 mM EDTA, 10% glycerol, 0.5% NP-40) or RIPA buffer (50 mM Tris-HCl pH 7.4, 150 mM NaCl, 1 mM EDTA, 0.1% SDS, 1% sodium deoxycholate, 1% NP-40) supplemented with cOmplete EDTA-free protease inhibitor cocktail (Roche, #11873580001) and phosphatase inhibitor cocktail (1.15 mM sodium molybdate, 4 mM sodium tartrate dihydrate, 10 mM β-glycerophosphate, 1 mM sodium fluoride, and 1 mM activated sodium orthovanadate). Lysates were centrifuged at 20,817 g for 10 min at 4°C, and supernatants were collected for BCA protein quantification (Pierce BCA Protein Assay Kit, #23227). Samples were denatured at 95°C for 7 min or 71°C for 5 min (only for MRPL36-related western blot samples) following addition of 4× loading buffer (250 mM Tris pH 6.8, 40% glycerol, 8% SDS, 0.02% bromophenol blue, 10% β-mercaptoethanol). Equal amounts of protein (5–10 μg) were separated on home-made Tris-HCl gels and transferred onto PVDF membranes (Millipore Immobilon-P, 0.45 μm, #1034466) or nitrocellulose membranes (Amersham Protran 0.45 μm NC, #10600041; only for MRPL36-related western blotting). Membranes were blocked with 5% non-fat milk, incubated with primary and HRP-conjugated secondary antibodies, and developed using Clarity or Clarity Max ECL substrates (Bio-Rad, #1705061, #1705062) with a ChemiDOC imaging system (Bio-Rad). Images were processed using Image Lab (Bio-Rad) and quantified using Fiji and GraphPad Prism.

### Nuclear-Cytoplasmic fractionation

Cells grown in 10-cm dishes were trypsinized, washed twice with 500 μL ice-cold DPBS, and centrifuged at 2500 g for 3 min at 4°C. Cell pellets were resuspended in 400 μL ice-cold CE buffer (10 mM HEPES pH 7.9, 10 mM KCl, 0.1 mM Na-EDTA, supplemented with protease and phosphatase inhibitor cocktails) and incubated on ice for 15 min with gentle mixing. NP-40 was then added to a final concentration of 0.05%, followed by vortexing for 5 s four times. Samples were centrifuged at 500 g for 5 min at 4°C, and the supernatant was collected as the cytoplasmic fraction. The nuclear pellet was gently resuspended in ice-cold CE buffer without disrupting the pellet and centrifuged at 4000 g for 4 min at 4°C. This washing step was repeated 3–5 times. The nuclear pellet was then resuspended in 100–200 μL ice-cold NE buffer (20 mM HEPES pH 7.9, 420 mM NaCl, 0.1 mM Na-EDTA, and 20% glycerol, supplemented with protease and phosphatase inhibitor cocktails), vortexed rigorously for 5 s multiple times, and incubated on ice for 20 min with intermittent vortexing. Cytoplasmic and nuclear lysates were sonicated using a water-cooled Bioruptor sonicator at high amplitude for 10 cycles (30 s on/30 s off). Lysates were centrifuged at 20,817 g for 10 min at 4°C, and supernatants were collected for BCA quantification and denatured at 95°C for 7 min following addition of 4× loading buffer.

### Mouse cortical neurons isolation and culture

(1) The coverslips for neuronal culture were prepared at least 1 day before cortical neuron isolation. Briefly, coverslips were sonicated in 1 M KOH for 1 h, washed three times for 30 min each with Milli-Q water, and then washed once with 100% ethanol in a sonication bath before being dried in a laminar flow hood. Coverslips were then coated overnight with poly-L-lysine hydrobromide (1 mg/mL; 400 μL per well of a 24-well plate; Merck, Cat# P2636), followed by washing twice with sterile water (Sigma, Cat# W3500-500ML) and drying in the hood. (2) Embryonic day 16.5 (E16.5) mito-QC reporter mouse embryos were collected and decapitated in cold HBSS (Gibco, Cat# 14025050). Heads were transferred into dishes containing ice-cold HBSS. Using fine forceps and scissors, the skin covering the skull was carefully removed, and the skull was opened. The intact brain was gently lifted out using forceps, and the meninges were carefully peeled away to minimize contamination from non-neuronal cells. The cerebellum was used to stabilize the brain during dissection. The olfactory bulbs were removed and the brain was then separated into two hemispheres along the midline. One hemisphere was placed medial side up so that the hippocampus was visible at the top, and the C-shaped, opaque hippocampus was gently removed from the medial wall. Using angled forceps, the underlying subcortical tissue, including the striatum and midbrain, was carefully scooped out. Isolated cortices were immediately transferred into cold HBSS and kept submerged throughout the procedure to preserve tissue viability. (3) Cortices were incubated in digestion medium containing 0.025% Trypsin-EDTA (Gibco, Cat# 25300054) and 0.125 mg/mL DNase I (Merck, Cat# 11284932001) at 37°C for 30 min in 15 mL Falcon tubes, followed by centrifugation at 1200 rpm for 5 min. The tissue was resuspended in dissociation medium consisting of Neurobasal medium (Gibco, Cat# 21103049) supplemented with 10% FBS, 1× B27 supplement (from 50× stock; Gibco, Cat# 17504044), 1× Penicillin-Streptomycin (from 100× stock; Gibco, Cat# 15140122), and 1% GlutaMAX (from 100× stock; Gibco, Cat# 35050061). Tissue was gently triturated approximately 20 times using 1 mL pipette tips (GILSON, Cat# F171501, D1000ST) to generate a homogeneous cell suspension. The suspension was filtered slowly, dropwise, through a 40 μm cell strainer (Greiner, Cat# 542040) into 50 mL Falcon tubes, centrifuged at 700 rpm for 7 min, and the pellet was resuspended in 2 mL culture medium (Neurobasal medium supplemented with B27, GlutaMAX, and Penicillin-Streptomycin). (3) A 15 μL aliquot of cell suspension was mixed with 15 μL Trypan Blue to determine viable cell density. Approximately 0.7 × 10⁵ live cells were plated onto each coverslip in a 24-well plate. An additional volume of culture medium was added to reach ∼150 μL per well during initial attachment to minimize evaporation. Cells were transferred to a humidified 37°C incubator with 5% CO₂, after adding an additional 450 μL medium to achieve a final volume of 600 μL per well. One-third of the culture medium was replaced every 5 days with fresh pre-warmed culture medium. Under these conditions, neurons could be maintained for at least 21 days in vitro. (4) At day 20, cells were treated with DMSO or FT671 (1μM) for 24h before fix with 3.7% PFA (pH 7.0, 200 mM HEPES) for 15 min at room temperature, quench with DMEM (pH7.4, 10 mM HEPES), and mounting with anti-fade Prolong-Diamond (Invitrogen, P36961). Images were acquired using a Zeiss LSM880 confocal microscope with a 63× objective and processed by Fiji and Adobe PhotoShop. Representative images are shown. Scale bar: 10 µm.

### siRNA screening and knockdown assay

The siRNA library targeting human E3 ligases and Deubiquitylases were from Dharmacon, Horizon. For siRNA screening, siRNA reverse transfection, compound treatment, fixation, and imaging were performed over a 3-day workflow. The assay was performed in 384 well CellCarrier Ultra microplates (Revvity #6057302) using automated liquid handlers, high content microscope, and image analysis pipeline. The screen was performed as 3 independent experiments, with 2 technical replicates per experiment, and randomised placement of siRNA in assay plates. This approach minimises enables consistency of phenotype to be assessed for each siRNA, and minimises any positional effects in assay plates. All volumes given are per-well. (i) On Day 1, 25 nL siRNA from a 20 µM stock (final concentration 10 nM in 50 µL) was dispensed into 384-well plates using the Echo 550 acoustic liquid handler. An OptiMEM–RNAiMAX mixture (1:200 dilution of RNAiMAX, mixed by pipetting and incubated at room temperature for 5 min) was then dispensed at 10 µL using the Multidrop Combi dispenser, followed by vortexing at 2000 rpm for 30 s and incubation at room temperature for 30 min. During this time, ARPE-19 mito-QC cells were prepared in penicillin/streptomycin-free DMEM/F12 complete medium. The cell suspension was dispensed using the Multidrop Combi at 1000 cells in 40 µL DMEM/F12, resulting in a final volume of 50 µL. (ii) On Day 2, after 16 h of transfection, the old medium was removed using the BioTek 405LS plate washer, and 50 µL fresh complete DMEM/F12 containing penicillin/streptomycin was added. (iii) On Day 3, the medium was removed and replaced with 50 µL fresh complete DMEM/F12 containing 10 µM oligomycin and 1 µM antimycin for 24 h treatment. (iv) On Day 4, cells were fixed and stained: media was removed and cells were washed twice with 50 µL PBS (BioTek 405LS), cells were fixed with 50µl 3.7% PFA, pH 7.0 (Formulatrix Tempest) for 15 min, followed by quenching twice with DMEM containing 10 mM HEPES (media removed by BioTek 405LS, DMEM/HEPES added with Multidrop Combi), and incubated for 10min. DMEM/HEPES was removed (BioTek 405LS), and 20 µL Hoechst 33342 (2 µg/mL in PBS) added (Formulatrix Tempest) for nuclear counterstaining, followed by 3× 50 µL PBS washes (BioTek 405LS), the plate was then sealed for imaging. (v) Imaging was performed using the Yokogawa CV7000 Cell Voyager ultra-fast confocal high-content imaging system, with imaging parameters optimized prior to acquisition. Settings were: confocal imaging mode, laser power 30% for all channels, 260ms exposure for Hoechst (Ex 405nm, Em 445/45); 250 ms for GFP (Ex 488nm, Em 525/50) and 400 ms for mCherry (Ex 561nm, Em 600/37) channels. For each well, six fields were imaged using a 40× objective. Images were analyzed using CellProfiler: individual mitochondria were identified based on thresholding the mCherry channel, and those with a high mCherry/GFP ratio classified as undergoing mitophagy. The threshold for this ratio was determined during development of the high-throughput assay as mitochondria with mCherry/GFP ratio 1.5 Standard Deviations or greater than the mean for control-treated cells. Cells were defined based on identifying nuclei (thresholding on Hoechst image), then expanding based on mCherry signal; low expressing cells (with low mCherry signal) were filtered out of the analysis.

For bench-scale siRNA knockdown experiments, siRNAs were reverse-transfected at a final concentration of 10 nM in penicillin/streptomycin-free complete medium using Lipofectamine RNAiMAX (Invitrogen). For TFEB and TFE3 co-transfection experiments, each siRNA was used at 10 nM, resulting in a final combined concentration of 20 nM. After 16 h, medium was gently replaced with fresh complete medium. Cells were treated or subjected to medium replacement 48 h post-transfection, followed by oligomycin A (1 μM) plus antimycin A (1 μM) treatment for an additional 24 h where indicated. Cells harvested 72 h post-transfection, with or without O/A treatment, were processed for western blotting, flow cytometry analysis of mitophagy activity or TMRM staining, or fixation and mounting for microscopy. Individual siRNAs were ordered from Dharmacon, Horizon: USP7 (J-006097-05, J-006097-06, J-006097-07, J-006097-08; sequences: AAGCGUCCCUUUAGCAUUA, GCAUAGUGAUAAACCUGUA, UAAGGACCCUGCAAAUUAU, GUAAAGAAGUAGACUAUCG), RNF26 (J-007060-05, J-007060-06, J-007060-07, J-007060-08; sequences: GCCGAGAGAGGCUCAAUGA, CGUAGUGGCUGCCUUCCUA, GCACUGAAAUCCUGAUGCG, UGUGUACUCUGCUGUAUAG), TFEB (J-009798-05, J-009798-06, J-009798-07, J-009798-08; sequences: GCAGAUGCCCAACACGCUA, UGAAAGGAGACGAAGGUUC, GCAGCCACCUGAAUGUGUA, CAACAGUGCUCCCAAUAGC) and TFE3 (J-009363-06, J-009363-07, J-009363-08, J-009363-09; sequences: GGAAUCUGCUUGAUGUGUA, GCUCAAGCCUCCCAAUAUC, CGCAGGCGAUUCAACAUUA, CAGAGCAGCUGGACAUUGA).

### High Resolution Respirometry

Cells were plated 24 h prior to high-resolution respirometry analysis using the Oroboros O2k system (Oxygraph-2k, Oroboros instruments, Austria). Before measurements, the instrument was calibrated according to the manufacturer’s instructions for approximately 1 h. U2OS USP7KO cells rescued with empty vector or WT USP7 were washed twice with DPBS, detached using trypsin, resuspended in complete DMEM medium, and counted. Cells were then pelleted by centrifugation at 300 g for 5 min, most of the supernatant was removed, and approximately 1 × 10⁶ cells were gently resuspended in 100 μL MiRO5 respiration buffer (Oroboros, #60101-01) immediately before measurement. Cell suspensions were added into chambers containing 2 mL MiRO5 buffer, and chamber lids were carefully closed. Respiration was monitored until routine respiration stabilized.

Cells were subsequently permeabilized with digitonin to a final concentration of 5 μg/mL (1 μL of 10 mg/mL stock) to selectively permeabilize the plasma membrane rather than mitochondrial outer membrane, and different mitochondrial respiratory states were assessed using the Substrate-Uncoupler-Inhibitor Titration protocol 8 (SUIT-008). Routine/leak respiration was first measured in the absence of exogenous mitochondrial substrates or ADP. Substrates and inhibitors were then sequentially injected into the chambers as follows: sodium pyruvate (5 mM) and malate (2 mM) as complex I-linked substrates, ADP (2.5 mM) to stimulate OXPHOS respiration, cytochrome c (10 μM) to assess mitochondrial outer membrane integrity, glutamate (10 mM) as an additional complex I substrate, succinate (10 mM) to support complex II respiration, CCCP stepwise titration to determine maximal uncoupled respiration, rotenone (0.5 μM) to inhibit complex I respiration, and antimycin A (2.5 μM) to inhibit complex III respiration and determine residual oxygen consumption. Oxygen consumption rates and respiratory parameters were recorded and analyzed using Oroboros DatLab software and expressed as pmol/(s*cells). After each experiment, chambers were thoroughly washed according to the manufacturer’s instructions.

### Animal studies

All animal breeding and experimental procedures were approved by the University of Dundee Ethical Review Committee and conducted under a UK Home Office project license in accordance with the Animals (Scientific Procedures) Act 1986. Mice were bred in-house and housed in sex-matched groups under a 12 h light/dark cycle at 21 ± 1°C with 55–65% humidity, with food and water provided ad libitum. Approximately 2-month-old male and female mito-QC mice on a C57BL/6J background were used for all experiments [15].

Mice were randomly divided into two groups: vehicle or FT671 (100 mg/kg, MedChemExpress, CAS: 1959551-26-8, #HY-107985) by oral gavage once daily for 5 consecutive days (n = 10 per group). FT671 was prepared in 10% DMAc (MedChemExpress, CAS: 127-19-5, #HY-W042416) and 90% PEG400 (Thermo Scientific, CAS: 25322-68-3, #B21992.30). Body weight was monitored daily during treatment. Mice were sacrificed on day 5, approximately 4 h after the final gavage, by terminal anesthesia followed by trans-cardiac DPBS perfusion. Tissues were collected for downstream analysis. Samples were either fixed overnight in 3.7% PFA (pH 7.0) at 4°C, followed by storage in 30% sucrose/DPBS for immunohistochemistry and confocal microscopy, or snap-frozen in liquid nitrogen for biochemical analysis.

For skeletal muscle analysis, tissues were embedded in OCT compound (Agar Scientific, #AGR1180) and cryosectioned (10 μm) using a Leica CM1860UV cryostat. Sections were mounted on glass slides (Leica, #3800202), washed with DPBS, counterstained with Hoechst 33258 (1 μg/mL) for 5 min, and mounted with Vectashield Antifade Medium (Vector Laboratories, #H-1000) before sealing with coverslips using clear polish nail.

### Immunolabeling of brain free-floating sections

Sagittal brain sections (50 μm) were prepared using a Leica SM2010R sledge microtome and stored in DPBS containing 0.04% sodium azide at 4°C. Free-floating sections were permeabilized in DPBS containing 0.3% Triton X-100, blocked with DPBS supplemented with 10% goat serum and 0.3% Triton X-100, and incubated overnight at room temperature with anti-calbindin-D28k antibody (Swant, #CB38, 1:1000). Sections were then washed and incubated with Pacific Blue-conjugated secondary antibody (Invitrogen, #P10994, 1:200) for 2 h. After additional washes, sections were mounted on adhesive slides (Leica, #3800202) using Vectashield Antifade Mounting Medium (Vector Laboratories, #H-1000) and sealed with coverslips.

### Tissue confocal microscopy and quantification of mitophagy *in vivo*

Tissue sections were imaged using a Zeiss LSM880 confocal microscope with a Plan-Apochromat 63× objective. Approximately 10 images from two sections were acquired per tissue sample for each animal. Quantification of mitolysosomes was performed using Volocity software (version 6.3, Perkin-Elmer) as previously described (Singh et al., 2021). All channels were processed using default fine filtering to reduce background noise. For skeletal muscle analysis, EGFP fluorescence was thresholded to define tissue area, whereas Pacific Blue fluorescence was used to define DG/CA neuronal regions in brain sections. Mitolysosomes were identified based on peaks in the mCherry/EGFP ratio channel, and false-positive signals were excluded using an additional mCherry intensity threshold. Threshold settings were kept constant within each experimental set. Mitophagy was quantified as the mean number of mitolysosomes per tissue area (μm²) normalized to mitochondrial content, or as mitolysosome area per tissue area.

### LCMS sample preparation

U2OS cells with USP7 knockout: reconstituted with empty vector (–), USP7-WT, and USP7-C223A were expanded in 6-cm dishes. Cells were detached by trypsinization, collected by centrifugation, and washed twice with ice-cold PBS. Cell pellets were lysed in 100 μL RIPA buffer supplemented with 200 mM chloroacetamide (CAA), phosphatase inhibitors, and protease inhibitors. Samples were snap-frozen and stored at −80°C until further processing. Five biological replicates were prepared for each condition. One replicate was used for preliminary quality-control testing, while the remaining four biological replicates were subjected to mass spectrometry analysis. Samples for mass spectrometry were processed using the S-Trap™ Rapid Universal MS Sample Prep protocol (S-Trap Mini, Prod. No. C02-mini-40; Protifi) according to the manufacturer’s instructions.

The dried peptides were resuspended in water with 0.015% dodecyl maltoside, 0.1% formic acid. The peptide solution was injected on a Vanquish Neo UHPLC System operating in trap and elute mode coupled with an Orbitrap Astral Mass Spectrometer (Thermo Fisher Scientific). The peptide solution was loaded onto a PepMap Neo Trap Cartridge (Thermo Fisher Scientific #174500) and analyzed on a C18 EASY-Spray HPLC Column (Thermo Fisher Scientific #ES906) using a gradient (4% - 55%) Buffer B (Buffer A: 0.1% formic acid in water; Buffer B: 0.08% formic acid in 80:20 acetonitrile:water, 0.5 min at 1.3 μL/min at 4% B, 0.1 min at 1.3 μL/min to 8% B, 0.4 min to 0.8 μL/min at 8% B, 17.6 min at 0.8 μL/min to 22.5% B, 9.1 min at 0.8 μL/min to 35% B, 0.5 min to 2.0 μL/min to 55% B, 0.6 min at 2.0 μL/min to 99% B, 1.2 min at 2.0 μL/min at 99% B). The eluted peptides were analyzed by data-independent acquisition mode on the mass spectrometer.

### LCMS Data Analysis

Peptide were searched against the Uniprot Swissprot Human database (released on 18/03/2021) using DiaNN (v1.8.1) [DiaNN: https://www.nature.com/articles/s41592-019-0638-x] operating in library free mode. Data filtering and statistical analysis were carried out in Python (v3.9.0) using the packages pandas (v2.2.3) and numpy (v.2.0.2) and R (v4.4.3) using the packages MSnbase (v2.32.0) and limma (v3.62.2) [Python Pandas: https://zenodo.org/records/13819579; Python Numpy: https://www.nature.com/articles/s41586-020-2649-2; R Limma: https://academic.oup.com/nar/article/43/7/e47/2414268; R MSnbase: https://academic.oup.com/bioinformatics/article/28/2/288/199094]. Briefly, protein groups identified with a single peptide or quantified in less than 75% of the replicates in at least 1 condition were filtered out. Protein intensities obtained from DiaNN were median normalized and missing values were imputed using MinProb method in R using the package MSnbase. Protein regulation was then assessed using LIMMA eBayes, and P-values were adjusted using Benjamini Hochberg multiple hypothesis correction. Proteins were considered significantly regulated if their corrected P-value was smaller than 0.05 and their fold change was greater than 1.5 or smaller than 1/1.5. KEGG pathway enrichment analysis of the mass spectrometry proteomics data was performed using OmicStudio tools (https://www.omicstudio.cn) and the c2.cp.kegg.v7.4 gene set.

### RNA-Seq Analysis

USP7-knockout U2OS cells reconstituted with empty vector, USP7-WT or USP7-C223A were harvested by trypsinization, washed twice with ice-cold PBS and collected by centrifugation into RNase/DNase-free tubes. Each sample contained 1× 10^6^ cells, and four biological replicates were prepared per condition. Cell pellets were snap-frozen in liquid nitrogen, stored at −80°C and shipped on dry ice to Azenta Life Sciences for RNA next generation sequencing using the Illumina NovaSeq platform with paired-end 150-bp reads. Raw FASTQ files and analysis results, including differential gene expression and Gene Ontology (GO) enrichment, were provided by Azenta. KEGG pathway enrichment analysis was performed using OmicStudio tools (https://www.omicstudio.cn) and the c2.cp.kegg.v7.4 gene set.

## Data availability

The RNA-sequencing data generated in this study have been deposited in the Gene Expression Omnibus (GEO) under accession number [GEO accession GSE333363]. The mass spectrometry proteomics data have been deposited to the ProteomeXchange Consortium via the PRIDE partner repository with the dataset identifier PXD080068.

## Software availability

A Shiny app created to explore the relation between LCMS and RNA-seq results is available at https://shiny.compbio.dundee.ac.uk/mgierlinski/public/prot_trans_merge.

## Quantification and statistical analysis

Fiji software was used to quantify the relative protein value for western blot band. Graphpad prism 9 was used to analyze the data using *t* test for 2 groups, one way ANOVA for more than 3 groups, and two-way ANOVA for multiple comparisons. All data are shown as mean ± SEM. *p*-values < 0.05 were considered as statistically significant.

## Generative Artificial Intelligence (AI)

Claude AI (Anthropic, version Opus 5.5) was used to reduce the word count in sections of the manuscript that had already been drafted.

## Acknowledgements

We thank members of the Ganley laboratory for critical reading of the manuscript. We are particularly grateful to Dr. Aniketh Bishnu for valuable assistance with animal experiments, and Dr. Miloš Stanojlović for mouse cortical neurons isolation, and to Dr. Pierpaolo Risiglione for expertise and support in measuring mitochondrial respiration.

## Data availability statement

The data supporting the conclusions of this study are available within the paper and its Supplemental materials.

## Abbreviations

ANOVA: analysis of variance
BSA: bovine serum albumin
CCCP: carbonyl cyanide m-chlorophenyl hydrazone
CTSB: cathepsin B
DMEM: Dulbecco’s modified Eagle medium
DUB: deubiquitylase
EBSS: Earle’s balanced salt solution
FC: fold change
FDR: false discovery rate
GEO: Gene Expression Omnibus
GFP: green fluorescent protein
GSEA: gene set enrichment analysis
KEGG: Kyoto Encyclopedia of Genes and Genomes
KO: knockout
LAMP1: lysosomal associated membrane protein 1
MRPL36: mitochondrial ribosomal protein L36
mtDNA: mitochondrial DNA
O/A: oligomycin A/antimycin A
OCR: oxygen consumption rate
OXPHOS: oxidative phosphorylation
PCA: principal component analysis
PFA: paraformaldehyde
PINK1: PTEN induced kinase 1
SEM: standard error of the mean
siRNA: small interfering RNA
TFEB: transcription factor EB
TFE3: transcription factor binding to IGHM enhancer 3
TMRM: tetramethylrhodamine methyl ester
USP7: ubiquitin specific peptidase 7
WT: wild type.

## References

[1] Ng MYW, Wai T, Simonsen A. Quality control of the mitochondrion. Dev Cell. 2021;56(7):881–905.

[2] Adriaenssens E, Ferrari L, Martens S. Orchestration of selective autophagy by cargo receptors. Current Biology. 2022;32(24):R1357–R1371.

[3] Ganley IG, Simonsen A. Diversity of mitophagy pathways at a glance. Journal of Cell Science. 2022;135(23):jcs259748.

[4] Martens S, Ganley IG. Regulation and roles of mammalian mitophagy. Nat Rev Mol Cell Biol. 2026.

[5] Clague MJ, Urbe S. Diverse routes to mitophagy governed by ubiquitylation and mitochondrial import. Trends Cell Biol. 2025;35(6):527–538.

[6] McShane E, Couvillion M, Ietswaart R, et al. A kinetic dichotomy between mitochondrial and nuclear gene expression processes. Molecular cell. 2024;84(8):1541–1555. e11.

[7] Kummer E, Ban N. Mechanisms and regulation of protein synthesis in mitochondria. Nature Reviews Molecular Cell Biology. 2021;22(5):307–325.

[8] Webb BD, Diaz GA, Prasun P. Mitochondrial translation defects and human disease. Journal of translational genetics and genomics. 2020;4:71.

[9] Martina JA, Diab HI, Lishu L, et al. The nutrient-responsive transcription factor TFE3 promotes autophagy, lysosomal biogenesis, and clearance of cellular debris. Science signaling. 2014;7(309):ra9–ra9.

[10] Settembre C, Di Malta C, Polito VA, et al. TFEB links autophagy to lysosomal biogenesis. Science. 2011;332(6036):1429–1433.

[11] Raben N, Puertollano R. TFEB and TFE3: linking lysosomes to cellular adaptation to stress. Annual review of cell and developmental biology. 2016;32(1):255–278.

[12] Nezich CL, Wang C, Fogel AI, et al. MiT/TFE transcription factors are activated during mitophagy downstream of Parkin and Atg5. Journal of Cell Biology. 2015;210(3):435– 450.

[13] Liu S, Ma L, Lv R, et al. Bacterial CipB is an exogenous receptor to drive the mitophagy-TFEB axis and promote pathogenesis. Journal of Cell Biology. 2025;225(1):e202503028.

[14] Park K, Lim H, Kim J, et al. Lysosomal Ca2+-mediated TFEB activation modulates mitophagy and functional adaptation of pancreatic β-cells to metabolic stress. Nature communications. 2022;13(1):1300.

[15] McWilliams TG, Prescott AR, Allen GF, et al. mito-QC illuminates mitophagy and mitochondrial architecture in vivo. Journal of Cell Biology. 2016;214(3):333–345.

[16] Bingol B, Tea JS, Phu L, et al. The mitochondrial deubiquitinase USP30 opposes parkin-mediated mitophagy. Nature. 2014;510(7505):370–375.

[17] Narendra D, Tanaka A, Suen D-F, et al. Parkin is recruited selectively to impaired mitochondria and promotes their autophagy. The Journal of Cell Biology. 2008;183(5):795–803.

[18] Li J, Qi W, Chen G, et al. Mitochondrial outer-membrane E3 ligase MUL1 ubiquitinates ULK1 and regulates selenite-induced mitophagy. Autophagy. 2015;11(8):1216–1229.

[19] Szargel R, Shani V, Abd Elghani F, et al. The PINK1, synphilin-1 and SIAH-1 complex constitutes a novel mitophagy pathway. Human molecular genetics. 2016;25(16):3476– 3490.

[20] Villa E, Proïcs E, Rubio-Patiño C, et al. Parkin-independent mitophagy controls chemotherapeutic response in cancer cells. Cell reports. 2017;20(12):2846–2859.

[21] Cao Y, Zheng J, Wan H, et al. A mitochondrial SCF-FBXL4 ubiquitin E3 ligase complex degrades BNIP3 and NIX to restrain mitophagy and prevent mitochondrial disease. The EMBO journal. 2023;42(13):EMBJ2022113033.

[22] Elcocks H, Brazel AJ, McCarron KR, et al. FBXL4 ubiquitin ligase deficiency promotes mitophagy by elevating NIX levels. The EMBO journal. 2023;42(13):EMBJ2022112799.

[23] Nguyen-Dien GT, Kozul KL, Cui Y, et al. FBXL4 suppresses mitophagy by restricting the accumulation of NIX and BNIP3 mitophagy receptors. The EMBO journal. 2023;42(13):EMBJ2022112767.

[24] Allen GF, Toth R, James J, et al. Loss of iron triggers PINK1/Parkin-independent mitophagy. EMBO Rep. 2013;14(12):1127–35.

[25] Montava-Garriga L, Singh F, Ball G, et al. Semi-automated quantitation of mitophagy in cells and tissues. Mech Ageing Dev. 2020;185:111196.

[26] Lazarou M, Sliter DA, Kane LA, et al. The ubiquitin kinase PINK1 recruits autophagy receptors to induce mitophagy. Nature. 2015;524(7565):309–314.

[27] Wilhelm LP, Zapata-Muñoz J, Villarejo-Zori B, et al. BNIP3L/NIX regulates both mitophagy and pexophagy. The EMBO journal. 2022;41(24):EMBJ2022111115.

[28] Marcassa E, Kallinos A, Jardine J, et al. Dual role of USP30 in controlling basal pexophagy and mitophagy. EMBO Rep. 2018;19(7).

[29] Rusilowicz-Jones EV, Jardine J, Kallinos A, et al. USP30 sets a trigger threshold for PINK1-PARKIN amplification of mitochondrial ubiquitylation. Life Sci Alliance. 2020;3(8).

[30] Kon N, Kobayashi Y, Li M, et al. Inactivation of HAUSP in vivo modulates p53 function. Oncogene. 2010;29(9):1270–1279.

[31] Hao Y-H, Fountain MD, Tacer KF, et al. USP7 acts as a molecular rheostat to promote WASH-dependent endosomal protein recycling and is mutated in a human neurodevelopmental disorder. Molecular cell. 2015;59(6):956–969.

[32] Zaman MM-U, Nomura T, Takagi T, et al. Ubiquitination-deubiquitination by the TRIM27-USP7 complex regulates tumor necrosis factor alpha-induced apoptosis. Molecular and cellular biology. 2013;33(24):4971–4984.

[33] Turnbull AP, Ioannidis S, Krajewski WW, et al. Molecular basis of USP7 inhibition by selective small-molecule inhibitors. Nature. 2017;550(7677):481–486.

[34] McWilliams TG, Prescott AR, Montava-Garriga L, et al. Basal mitophagy occurs independently of PINK1 in mouse tissues of high metabolic demand. Cell metabolism. 2018;27(2):439–449. e5.

[35] Phung TK, Berndsen K, Shastry R, et al. CURTAIN—A unique web-based tool for exploration and sharing of MS-based proteomics data. Proceedings of the National Academy of Sciences. 2024;121(7):e2312676121.

[36] Vázquez CL, Colombo MI. Assays to assess autophagy induction and fusion of autophagic vacuoles with a degradative compartment, using monodansylcadaverine (MDC) and DQ-BSA. Methods in enzymology. 2009;452:85–95.

[37] Yevshin I, Sharipov R, Kolmykov S, et al. GTRD: a database on gene transcription regulation—2019 update. Nucleic acids research. 2019;47(D1):D100–D105.

[38] La Spina M, Contreras PS, Rissone A, et al. MiT/TFE family of transcription factors: an evolutionary perspective. Frontiers in Cell and Developmental Biology. 2021;8:609683.

[39] Vega-Rubin-de-Celis S, Peña-Llopis S, Konda M, et al. Multistep regulation of TFEB by MTORC1. Autophagy. 2017;13(3):464–472.

[40] Zhao J-F, Shpiro N, Sathe G, et al. Targeted dephosphorylation of TFEB promotes its nuclear translocation. Iscience. 2024;27(8).

[41] Matthews I, Birnbaum A, Gromova A, et al. Skeletal muscle TFEB signaling promotes central nervous system function and reduces neuroinflammation during aging and neurodegenerative disease. Cell reports. 2023;42(11).

[42] Yin Q, Jian Y, Xu M, et al. CDK4/6 regulate lysosome biogenesis through TFEB/TFE3. Journal of Cell Biology. 2020;219(8):e201911036.

[43] de la Cruz-López KG, Castro-Muñoz LJ, Reyes-Hernández DO, et al. Lactate in the regulation of tumor microenvironment and therapeutic approaches. Frontiers in oncology. 2019;9:1143.

[44] Aguer C, Gambarotta D, Mailloux RJ, et al. Galactose enhances oxidative metabolism and reveals mitochondrial dysfunction in human primary muscle cells. PloS one. 2011;6(12):e28536.

[45] Zhou R, Yazdi AS, Menu P, et al. A role for mitochondria in NLRP3 inflammasome activation. Nature. 2011;469(7329):221–225.

[46] de Brito Monteiro L, Davanzo GG, de Aguiar CF, et al. Using flow cytometry for mitochondrial assays. MethodsX. 2020;7:100938.

[47] Kane LA, Lazarou M, Fogel AI, et al. PINK1 phosphorylates ubiquitin to activate Parkin E3 ubiquitin ligase activity. Journal of Cell Biology. 2014;205(2):143–153.

[48] Kazlauskaite A, Kondapalli C, Gourlay R, et al. Parkin is activated by PINK1-dependent phosphorylation of ubiquitin at Ser65. Biochem J. 2014;460(1):127–39.

[49] Koyano F, Okatsu K, Kosako H, et al. Ubiquitin is phosphorylated by PINK1 to activate parkin. Nature. 2014;510(7503):162–+.

[50] Zorova LD, Popkov VA, Plotnikov EY, et al. Mitochondrial membrane potential. Analytical biochemistry. 2018;552:50–59.

[51] Cottet-Rousselle C, Ronot X, Leverve X, et al. Cytometric assessment of mitochondria using fluorescent probes. Cytometry Part A. 2011;79(6):405–425.

[52] Brown A, Amunts A, Bai X-c, et al. Structure of the large ribosomal subunit from human mitochondria. Science. 2014;346(6210):718–722.

[53] Prestele M, Vogel F, Reichert AS, et al. Mrpl36 is important for generation of assembly competent proteins during mitochondrial translation. Molecular biology of the cell. 2009;20(10):2615–2625.

[54] Richter U, Ng KY, Suomi F, et al. Mitochondrial stress response triggered by defects in protein synthesis quality control. Life science alliance. 2019;2(1).

[55] Singh F, Wilhelm L, Prescott AR, et al. PINK1 regulated mitophagy is evident in skeletal muscles. Autophagy Rep. 2024;3(1):2326402.

[56] Valente EM, Abou-Sleiman PM, Caputo V, et al. Hereditary early-onset Parkinson’s disease caused by mutations in PINK1. Science. 2004;304(5674):1158–60.

[57] Antico O, Thompson PW, Hertz NT, et al. Targeting mitophagy in neurodegenerative diseases. Nat Rev Drug Discov. 2025;24(4):276–299.

[58] Korchak EJ, Sharafi M, Jaen Maisonet I, et al. Functional spectrum of USP7 pathogenic variants in Hao–Fountain syndrome: Insights into the enzyme’s activity, stability, and allosteric modulation. Proceedings of the National Academy of Sciences. 2025;122(39):e2510252122.

[59] Chen H, Ferguson CJ, Mitchell DC, et al. The Hao-Fountain syndrome protein USP7 regulates neuronal connectivity in the brain via a novel p53-independent ubiquitin signaling pathway. Cell reports. 2025;44(2).

[60] Rafeienejad F, Keyhani E, Akbarfahimi N, et al. Neurodevelopmental disorder: Hao– Fountain syndrome with USP7 mutation—a case report. Journal of Medical Case Reports. 2025;19(1):363.

[61] Sun M, Li Q, Zhang Y, et al. Identification of two variants c. 2697A> C and c. 3305A> C in USP7 by analysis of whole-exome sequencing in Chinese patients with Hao-Fountain syndrome. Global Medical Genetics. 2024;11(01):013–019.

[62] Wimmer MC, Brennenstuhl H, Hirsch S, et al. Hao-Fountain syndrome: 32 novel patients reveal new insights into the clinical spectrum. Clinical Genetics. 2024;105(5):499–509.

[63] Yan M, Su L, Wu K, et al. USP7 promotes cardiometabolic disorders and mitochondrial homeostasis dysfunction in diabetic mice via stabilizing PGC1β. Pharmacological research. 2024;205:107235.

[64] Takla M, Keshri S, Rubinsztein DC. The post-translational regulation of transcription factor EB (TFEB) in health and disease. The EMBO Reports. 2023;24(11):EMBR202357574.

[65] Tan A, Prasad R, Lee C, et al. Past, present, and future perspectives of transcription factor EB (TFEB): mechanisms of regulation and association with disease. Cell Death & Differentiation. 2022;29(8):1433–1449.

[66] Ong AJS, Bladen CE, Tigani TA, et al. The KEAP1–NRF2 pathway regulates TFEB/TFE3-dependent lysosomal biogenesis. Proceedings of the National Academy of Sciences. 2023;120(22):e2217425120.

[67] Nardone C, Palanski BA, Scott DC, et al. A central role for regulated protein stability in the control of TFE3 and MITF by nutrients. Molecular cell. 2023;83(1):57–73. e9.

[68] Huang Y, Luo G, Peng K, et al. Lactylation stabilizes TFEB to elevate autophagy and lysosomal activity. Journal of Cell Biology. 2024;223(11):e202308099.

[69] Lear TB, Larsen MB, Lin B, et al. Inhibition of virally induced TFEB proteasomal degradation as a host-centric therapeutic approach for coronaviral infection. Science advances. 2025;11(23):eadv4033.

[70] Keshri S, Vicinanza M, Takla M, et al. USP7 protects TFEB from proteasome-mediated degradation. Cell Rep. 2024;43(11):114872.

[71] Li M, Chen D, Shiloh A, et al. Deubiquitination of p53 by HAUSP is an important pathway for p53 stabilization. Nature. 2002;416(6881):648–653.

[72] Li M, Brooks CL, Kon N, et al. A Dynamic Role of HAUSP in the p53-Mdm2 Pathway. Molecular Cell. 2004;13(6):879–886.

[73] Cummins JM, Rago C, Kohli M, et al. Disruption of HAUSP gene stabilizes p53. Nature. 2004;428(6982):1–2.

[74] Kim RQ, Sixma TK. Regulation of USP7: A High Incidence of E3 Complexes. J Mol Biol. 2017;429(22):3395–3408.

[75] Sijm A, Atlasi Y, van der Knaap JA, et al. USP7 regulates the ncPRC1 Polycomb axis to stimulate genomic H2AK119ub1 deposition uncoupled from H3K27me3. Science Advances. 2022;8(44):eabq7598.

[76] Su D, Wang W, Hou Y, et al. Bimodal regulation of the PRC2 complex by USP7 underlies tumorigenesis. Nucleic Acids Research. 2021;49(8):4421–4440.

[77] Brady OA, Jeong E, Martina JA, et al. The transcription factors TFE3 and TFEB amplify p53 dependent transcriptional programs in response to DNA damage. Elife. 2018;7.

