## Supplemental_Figures for "Loss of USP7 couples lysosome activation and mitochondrial dysfunction to enhance mitophagy"

[*]Corresponding author. Email: i.ganley@dundee.ac.uk (I.G.G.)

Figure S1: Quality control and validation of the siRNA screening assay

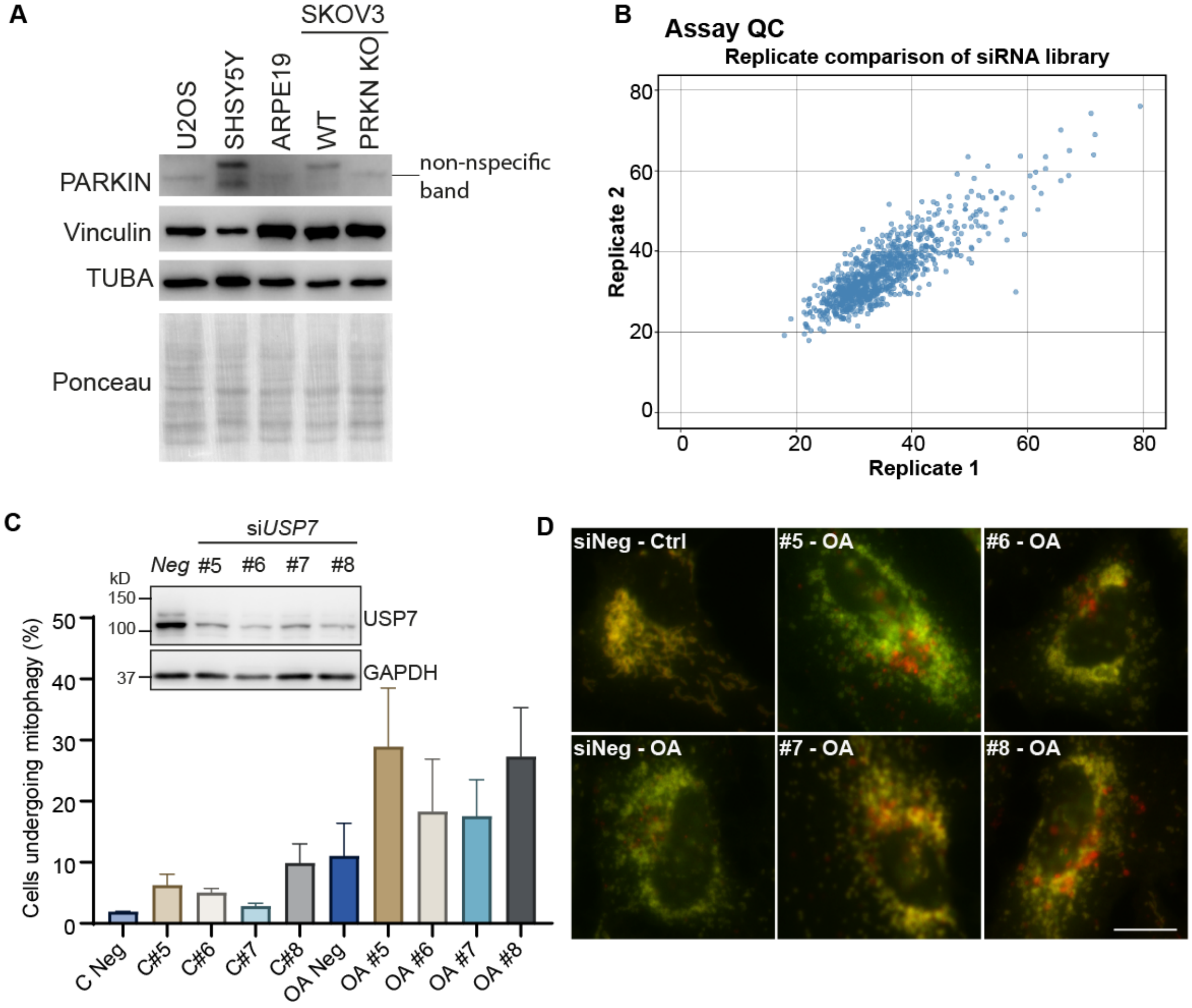


**Figure S1.** Quality control and validation of the siRNA screening assay. **(A)** PARKIN expression level in different cell lines. PRKN-knockout/KO SKOV3 cells were used as a negative control to assess anti-PARKIN antibody specificity. **(B)** Assay quality control showing strong correlation between representative replicate 1 and replicate 2 screening datasets. **(C and D)** Validation of individual USP7 siRNAs and mitophagy in ARPE-19 cells (flow cytometry and IF). ARPE-19 mito-QC cells were reverse-transfected with four independent siRNAs targeting USP7, derived from the original screening SMARTpool, or negative control siRNA (10 nM) for 3 days, followed by O/A for 24 h prior to mitophagy analysis by flow cytometry and microscopy. Scale bar, 10 μm. n=2.

### Figure S2: Validation of USP7 as a regulator of mitophagy and autophagy

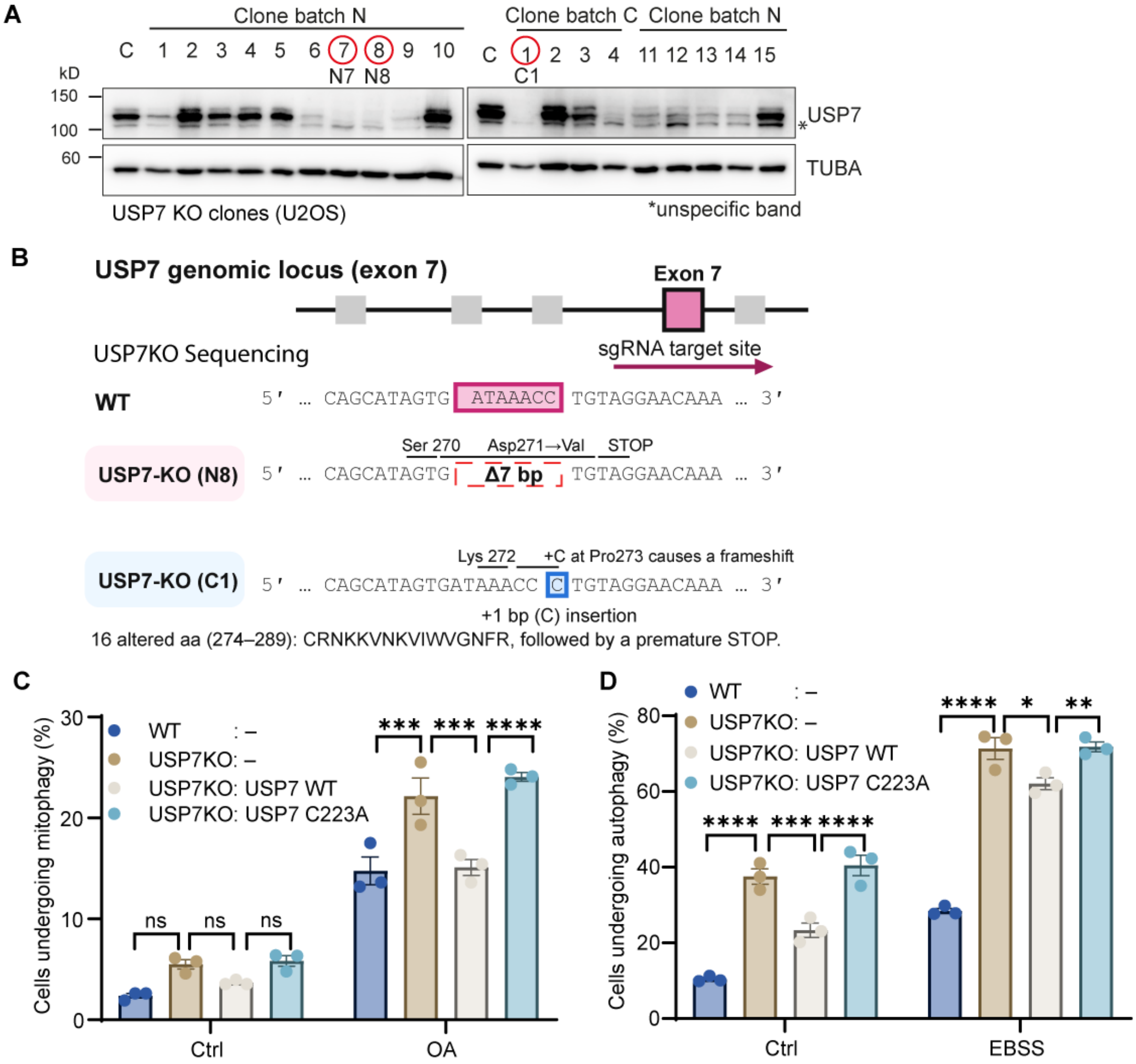



**Figure S2.** Validation of USP7 as a regulator of mitophagy and autophagy. **(A)** Generation and validation of USP7 knockout U2OS cells. U2OS cells were transfected with pX459 vector containing gRNAs targeting USP7, followed by puromycin selection for 2 days, recovery, and single-clone isolation. USP7 knockout clones were validated by western blot analysis of USP7 protein levels. **(B)** Sequencing of the homozygous USP7 knockout clones N8 and C1. N8 carries a 7-nucleotide deletion (“ATAAACC”), resulting in a frameshift and a premature stop codon. C1 carries a single-nucleotide insertion (“C”), resulting in a frameshift that introduces 16 altered amino acids before a premature stop codon. **(C)** Validation of mitophagy phenotypes in an independent USP7 knockout clone (C1). Related to Fig. 2C, an additional USP7 knockout clone (C1) and USP7 rescue cells expressing the mito-QC were used to validate the mitophagy by flow cytometry. Data are shown as mean ± SEM (n=3), significance calculated using two-way ANOVA followed by Tukey's multiple comparisons test. (**D)** Analysis of general autophagy in USP7 knockout and rescue cells. Basal and starvation-induced autophagy (EBSS, 3 h) were examined in U2OS USP7 knockout cells rescued with empty vector (–), WT USP7, or catalytically dead USP7 (C223A) using the auto-QC reporter assay by flow cytometry. Data are shown as mean ± SEM (n=3), significance calculated using two-way ANOVA followed by Tukey's multiple comparisons test. For all experiments, statistical significance is indicated as follows: *$p < 0.05$, **$p < 0.01$, ***$p < 0.001$, ****$p < 0.0001$; ns, not significant.

Figure S3: Proteomics and transcriptomics quality control and lysosomal pathway analysis

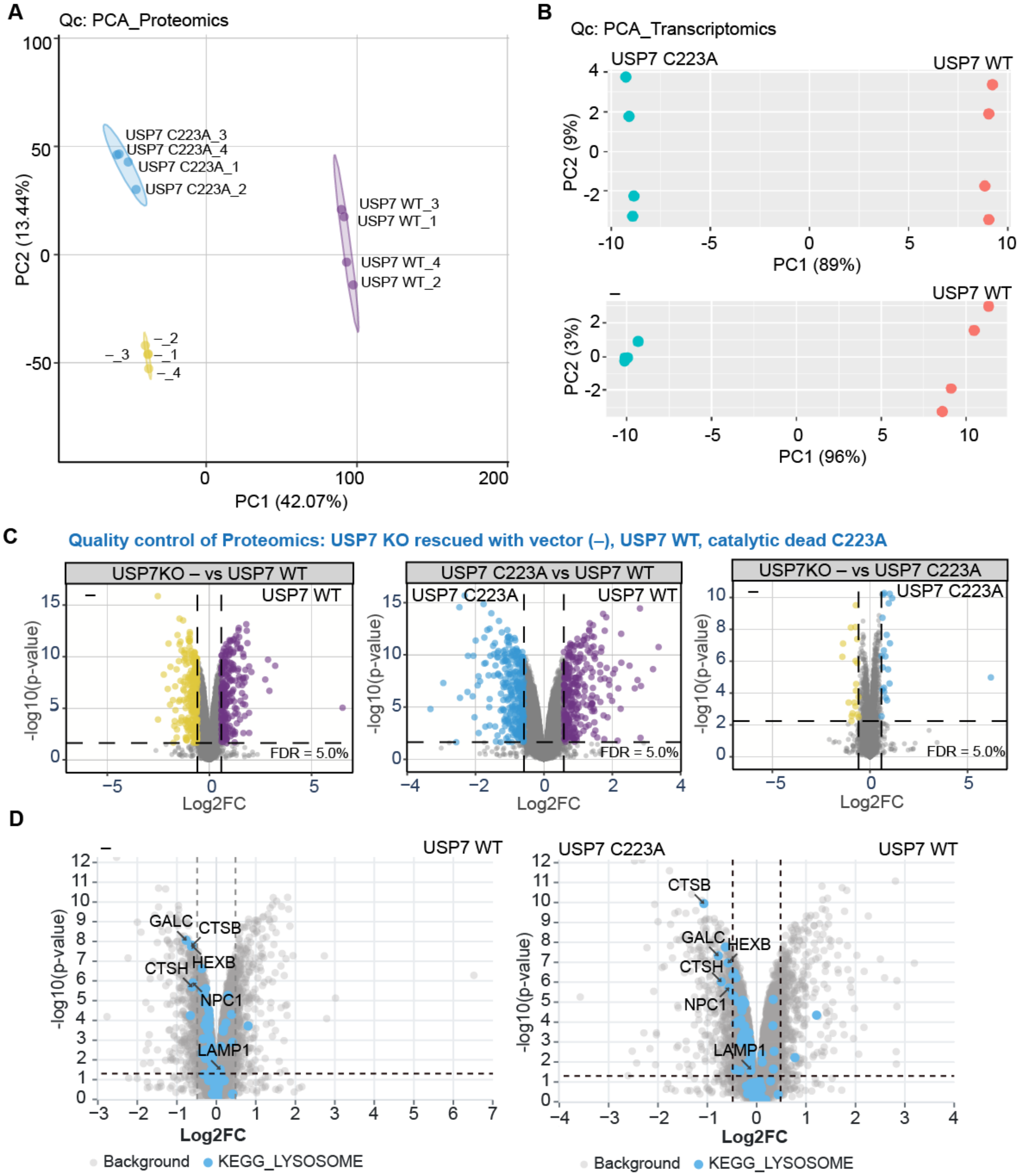


**Figure S3.** Quality control of proteomic and transcriptomic datasets and lysosomal pathway analysis of proteomics data. (**A and B)** Technical quality control of proteomic (A) and transcriptomic (B) datasets by principal component analysis (PCA). All four biological replicates clustered closely within each group and were clearly separated from the other experimental groups. (**C)** Functional quality control of the proteomics dataset. Comparisons among USP7-KO cells with empty vector (–), USP7-WT, and USP7-C223A revealed substantial differences between empty vector (–) and USP7-WT, as well as between USP7-C223A and USP7-WT, whereas empty vector (–) and USP7-C223A samples showed comparatively similar profiles. (**D)** CURTAIN analysis of the KEGG_LYSOSOME gene set from the proteomics dataset. Comparisons between empty vector (–) and USP7-WT, as well as USP7-C223A and USP7-WT, are shown. Representative lysosomal proteins highlighted include CTSB, CTSH, HEXB, GALC, NPC1, and LAMP1.

Figure S4: Validation of TFEB/TFE3 activation and siRNA-mediated depletion

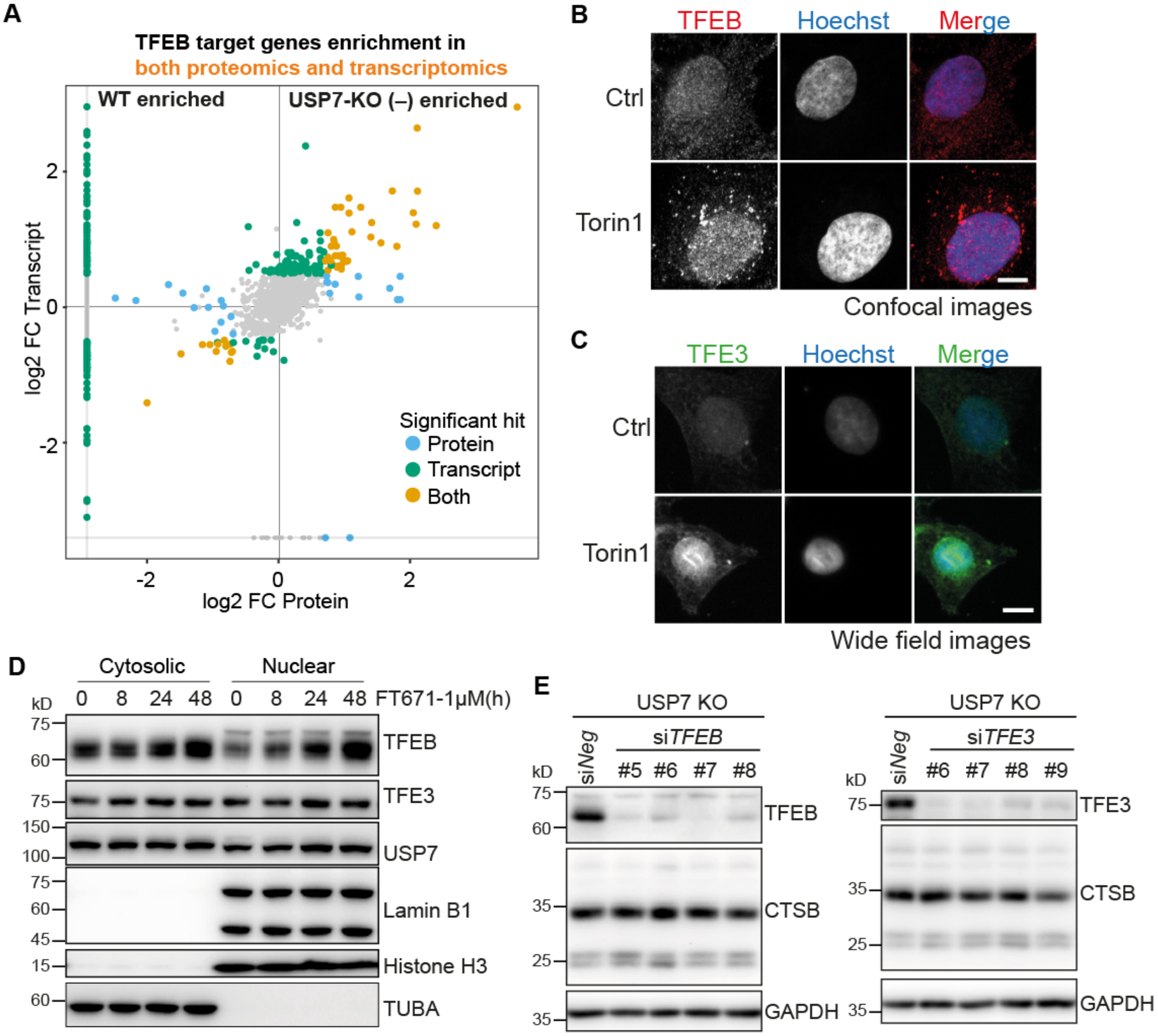



**Figure S4.** Validation of TFEB/TFE3 activation and knockdown experiments. **(A)** Integrated correlation analysis of proteomic and transcriptomic changes in TFEB target genes between USP7-KO empty vector (–) and WT USP7 rescue cells. Proteomic and transcriptomic datasets were plotted together, using WT USP7 rescue cells as the reference control. Thresholds were set at FC = 1.4 and FDR (adjusted p value) = 0.05. Orange dots indicate genes significantly altered at both the protein and mRNA levels, blue dots indicate changes detected only at the protein level, and green dots indicate changes detected only at the mRNA level. (**B and C**) Validation of TFEB and TFE3 immunostaining conditions. U2OS WT cells were treated with 250 nM Torin1 for 3 h prior to PFA fixation and immunostaining with anti-TFEB and Hoechst (A), or anti-TFE3 and Hoechst (B). Images were acquired using confocal (A) or wide-field (B) microscopy. Scale bar, 10 μm. (**D)** Nuclear enrichment of TFEB and TFE3 following FT671 treatment assessed by cytoplasmic–nuclear fractionation. U2OS WT cells were treated with FT671 for the indicated durations and subjected to cytoplasmic–nuclear fractionation followed by western blot analysis. (**E)** TFEB or

TFE3 knockdown alone does not alter CTSB expression levels. U2OS USP7-KO cells were reversely transfected with siRNAs targeting TFEB (10 nM), TFE3 (10 nM), or non-targeting control siRNA (10 nM), and cells were lysed 72 h post-transfection for western blot analysis.

### Figure S5: Loss of USP7 function impairs mitochondrial respiration and membrane potential

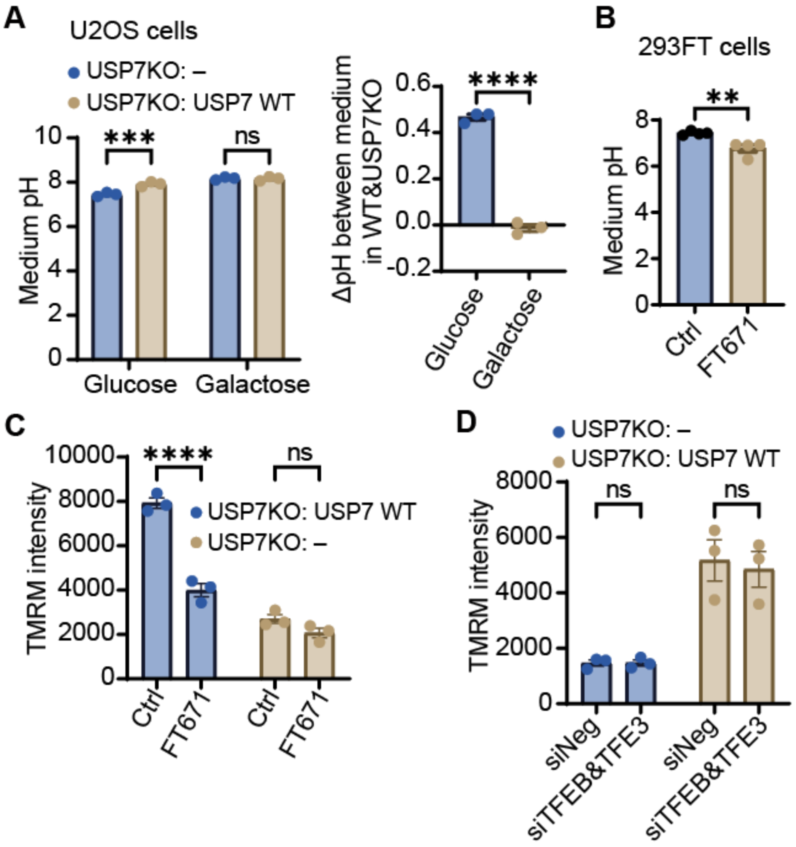


**Figure S5.** Loss of USP7 function impairs mitochondrial respiration and membrane potential. (**A**) USP7 deficiency decreases medium pH in glucose-containing medium but not galactose medium, suggesting altered mitochondrial metabolism. U2OS USP7-KO cells with empty vector (–) or WT USP7 were plated at high density in glucose-containing medium. The following day, cells reached near-confluence and were cultured in either galactose- or glucose-containing DMEM for 1-2 days until visible medium color changes occurred. Medium pH was then measured using a pH meter. Data are shown as mean ± SEM (n=3), significance calculated using two-way ANOVA followed by Šídák's multiple comparisons test for the left panel, and unpaired t test for the right panel. (**B)** Pharmacological inhibition of USP7 decreases medium pH in 293FT cells. 293FT cells were plated at high density and treated with FT671 for 1-2 days until medium color changes were observed. Medium pH was then measured using a pH meter. Data are shown as mean ± SEM (n= n=4), significance calculated using unpaired t test. **(C)** FT671 decreases mitochondrial membrane potential in WT but not USP7-KO cells. U2OS USP7-KO cells with empty vector (–) or WT USP7 were treated with FT671 for 48 h, followed by TMRM staining and flow cytometry analysis of mitochondrial membrane potential. Data are shown as mean ± SEM (n=3), significance calculated using two-way ANOVA followed by Šídák's multiple comparisons test. (**D**) TFEB/TFE3 knockdown does not affect mitochondrial membrane potential. U2OS USP7-KO cells with empty vector (–) or WT USP7 were reverse-transfected with siRNAs targeting TFEB and TFE3 or negative control siRNA. Following medium replacement and recovery, cells were stained with TMRM 72 h post-transfection and analyzed by flow cytometry. Data are shown as mean ± SEM (n=3), significance calculated using two-way ANOVA followed by Šídák's multiple comparisons test. For all experiments, statistical significance is indicated as follows: **$p < 0.01$, ***$p < 0.001$, ****$p < 0.0001$; ns, not significant.

### Figure S6: Mitochondrial translation defects contribute to USP7-regulated mitophagy

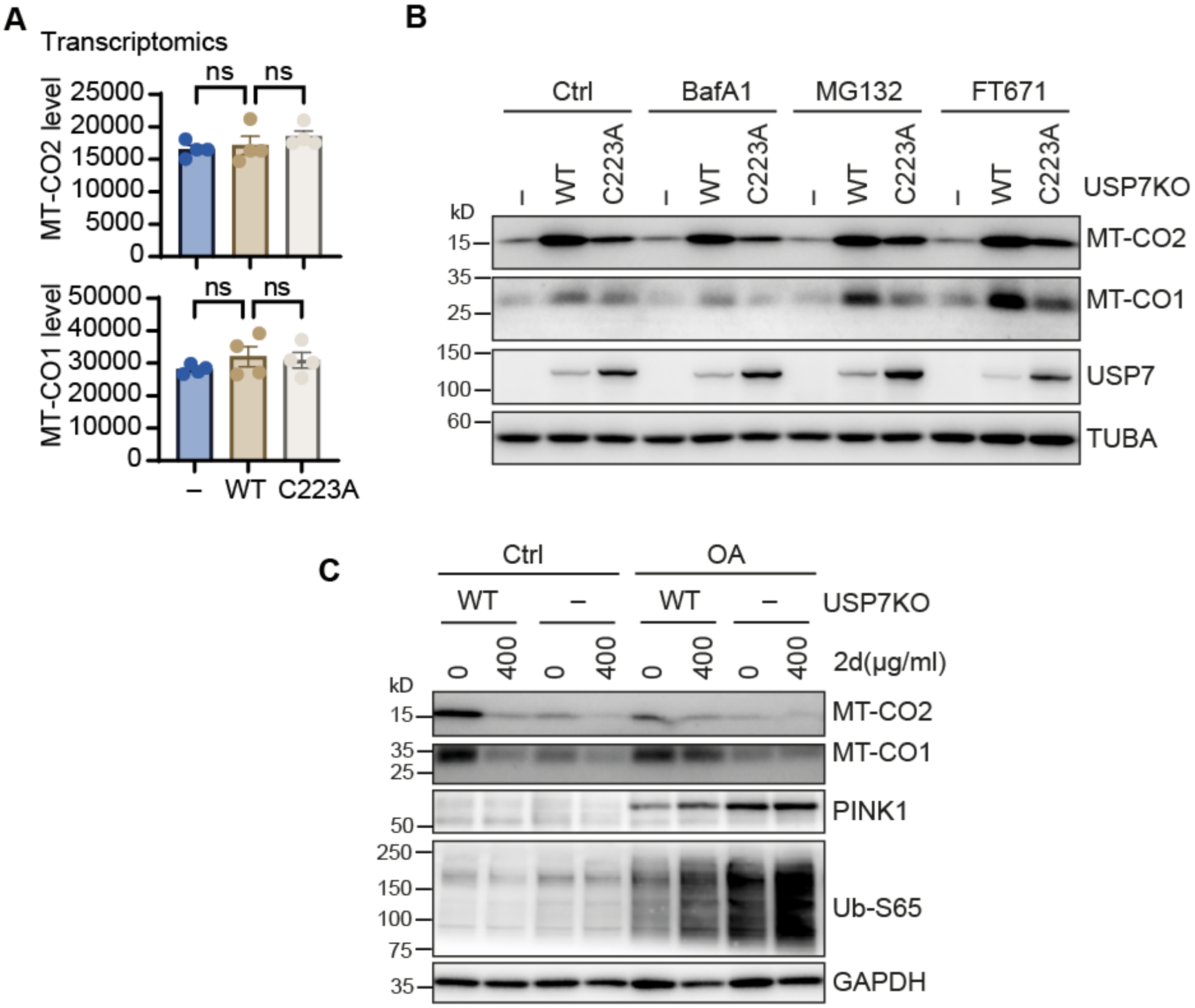



**Figure S6.** Mitochondrial translation defects contribute to USP7-regulated mitophagy. **(A)** Transcriptomic analysis of MT-CO2 and MT-CO1 mRNA levels. MT-CO2 and MT-CO1 transcript levels obtained from transcriptomic datasets of USP7-KO cells rescued with empty vector (–), WT USP7, or USP7-C223A were quantified. Data are shown as mean ± SEM (n=4), significance calculated using one-way ANOVA followed by Tukey's multiple comparisons test, ns, not significant. **(B)** Blocking protein degradation pathways does not restore MT-CO1 or MT-CO2 levels. USP7-KO cells rescued with empty vector (–), WT USP7, or USP7-C223A were plated for 24 h prior to treatment with BafA1 (50 nM), MG-132 (5 μM), or FT671 (10 μM) for 9 h. Cells were harvested in RIPA buffer and analyzed by western blotting. **(C)** Chloramphenicol decreases MT-CO2/MT-CO1 expression and increases PINK1 and phospho-ubiquitin Ser65 levels. USP7-KO cells rescued with empty vector (–) or WT USP7 were treated with chloramphenicol for 2 days prior to western blot analysis.

### Figure S7. FT671 does not affect mitophagy in calbindin-positive neurons of the hippocampus

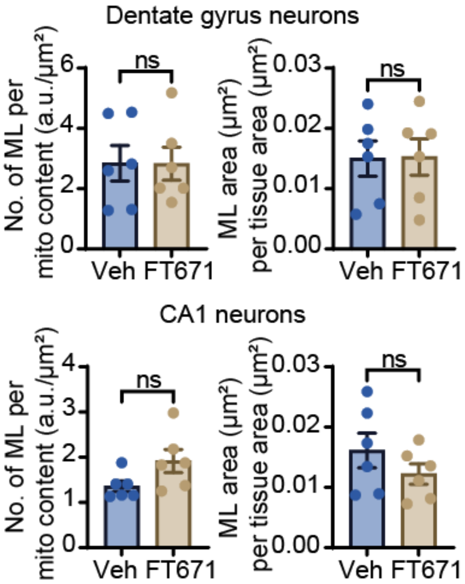


**Figure S7.** FT671 does not affect mitophagy in calbindin-positive DG/CA1 neurons of the hippocampus. Half brains from mice treated with vehicle or FT671 were cryosectioned into 50 μm sections, and samples were stained overnight at room temperature with anti-calbindin antibody (1:500), followed by incubation with Pacific Blue-conjugated secondary antibody (1:250) for 2 h at room temperature. Sections were counterstained with Hoechst and confocal images of calbindin-positive DG (Dentate gyrus neurons) and CA1 neurons were acquired, and mitophagy was quantified using Volocity software. Data are shown as mean ± SEM (n=6), significance calculated using unpaired t test, ns nonsignificant.

**Table S1.** siRNA screening dataset of human E3 ligases and DUBs regulating mitophagy

**Table S2.** Proteomic analysis of USP7-KO cells rescued with empty vector (–), USP7 WT, or USP7 C223A

**Table S3.** Transcriptomic analysis of USP7-KO cells rescued with empty vector (–), USP7 WT, or USP7 C223A
